# Multidimensional Modeling of Lymphatic Waveforms Links Transport Dysfunction to Tissue Remodeling in Lymphedema

**DOI:** 10.64898/2026.12.07.772108

**Authors:** Hwayeong Cheon, Jae Yong Jeon

## Abstract

Near-infrared fluorescence lymphangiography visualizes lymphatic drainage, but dynamic signals may contain additional information about physiological function. We applied controlled exercise interventions to generate distinct functional states in a secondary lymphedema animal model and measured local lymphatic fluorescence dynamic signals using short-wave infrared imaging. A mathematical representation of pulsatile events yielded eight features grouped into four domains describing amplitude, rhythm, frequency and spectral organization. Here we show that experimental states differ in their multivariate waveform profiles. Impaired lymphatic transport coincides with diminished pulsatile activity and disordered rhythms, whereas greater recovery is associated with more organized signals and reduced collagen deposition. Multivariate classification distinguished the four experimental groups with 83.3% accuracy under leave-one-animal-out cross-validation, and regression related waveform domains to early interstitial fluid clearance and terminal histological remodeling. These findings establish a quantitative framework for describing lymphatic physiological states, although independent validation is required to determine predictive generalizability.

## Introduction

Lymphedema is a disorder of interstitial fluid accumulation characterized by lymphatic transport dysfunction and tissue remodeling, including fibrosis and adipose expansion^1–3^. Secondary lymphedema commonly develops after cancer treatment involving lymph node dissection and radiotherapy and remains difficult to reverse once persistent lymphatic dysfunction and tissue remodeling become established^4–6^. Collecting lymphatic vessels (LVs) contribute to tissue fluid homeostasis through spontaneous contractions that act together with extrinsic forces to support lymphatic fluid transport^7,8^. Although clinical assessment, including limb measurements, static lymphatic imaging, and bioimpedance, characterizes disease manifestations, they provide limited information about the temporal patterns of collecting-vessel activity^6,9,10^. Characterizing these patterns in vivo may help clarify how local lymphatic activity relates to transport dysfunction and tissue remodeling.

Near-infrared fluorescence indocyanine green lymphangiography (NIRF-ICGL) is a specialized technique to visualize superficial lymphatic pathways, dermal backflow (DB), and abnormal lymphatic drainage patterns in lymphedema^10–14^. Conventional interpretation is primarily based on static fluorescence distribution, vessel morphology, and DB patterns. These features are valuable for anatomical assessment and disease staging but do not directly quantify the temporal contractile activity of collecting LVs^15,16^. Time-resolved recordings also observe pulsatile fluorescence changes associated with lymphatic propulsion, enabling dynamic assessment of lymphatic activity such as pulsatile amplitude, contraction timing, waveform regularity, stasis-related low-frequency behavior, and spectral organization^15,17^. However, the extent to which the combined amplitude, timing, and spectral characteristics of these signals reflect functional impairment and tissue remodeling remains incompletely understood. We refer to the integrated analysis of these waveform characteristics as “lymphangio-dynamics”^18^. Because fluorescence intensity is influenced by tracer concentration, tissue depth, and optical acquisition conditions, waveform features must be interpreted within these measurement constraints^19–21^. Short-wave infrared (SWIR) fluorescence imaging provides technical advantages for resolving these dynamic signals. Compared with conventional silicon-based NIR-I detection, InGaAs-based SWIR imaging detects longer-wavelength components of ICG fluorescence, where tissue scattering and background interference are reduced^22–25^.

Complex physiological systems may exhibit functional properties that cannot be fully characterized through passive observation under a single condition. Perturbation-based approaches provide a means of revealing otherwise poorly observable dynamics by eliciting responses across distinct physiological conditions^26,27^. In the lymphatic system, controlled exercise provides a physiologically relevant perturbation because skeletal-muscle contraction generates extrinsic lymph propulsion, while associated changes in interstitial pressure, lymphatic burden, and flow can modulate intrinsic collecting-vessel pumping^7,8^. Exercise has also been investigated as a therapeutic intervention in breast cancer-related lymphedema (BCRL)^28–31^. Previous near-infrared fluorescence studies have demonstrated exercise-related changes in lymph propulsion^32^, while experimental lymphedema studies have shown improvements in lymphatic drainage and tissue remodeling following exercise^33^. Unlike additional surgical or pharmacological interventions, graded treadmill exercise allows systematic control of intensity, duration, and frequency while maintaining a common lymphatic injury model. Accordingly, we used controlled exercise to generate experimentally distinguishable functional states in which relationships between multidimensional lymphatic waveform characteristics and independently assessed biological phenotypes could be investigated.

In this study, we investigated whether the range of lymphatic functional phenotypes generated by controlled exercise could reveal systematic relationships among lymphatic pumping/contractile dynamics, transport dysfunction, and tissue remodeling. We acquired time-resolved collecting-vessel fluorescence signals using SWIR imaging and developed a phenomenological mathematical framework to characterize contraction-associated pulsatile activity. Eight waveform-derived features were organized into four physiologically interpretable domains representing amplitude, rhythm, frequency, and spectral-contractile activity. We then examined their multivariate organization and ability to discriminate experimentally differentiated functional states using principal component analysis (PCA) and PCA-based linear discriminant analysis (PCA-LDA). The relationships between these waveform characteristics and independently assessed biological features were evaluated through correlation analysis and internally cross-validated regression. We hypothesized that controlled perturbation would generate distinguishable lymphatic functional phenotypes characterized by coordinated changes in waveform amplitude, rhythmicity, and spectral organization, and that these multidimensional characteristics would reflect corresponding differences in lymphatic transport and tissue remodeling.

## Materials and Methods

### Preparation of upper-limb lymphedema animal models

All animal procedures were approved by the IACUC of the Asan Institute for Life Sciences (approved #: 2025-20-150). The IACUC adheres to the Institute of Laboratory Animal Resources (ILAR) guide and the Animal Research. Among the available experimental models of lymphedema, the upper-limb lymphedema model was selected to better reproduce the anatomical and pathophysiological characteristics of BCRL observed in patients^18,34,35^. A total of 34 male Sprague–Dawley rats, aged 8–9 weeks and weighing 280–320 g, were enrolled (Ja Bio, Suwon, Republic of Korea). Eight animals served as normal controls (NORM) and did not undergo lymphatic injury or exercise intervention. The remaining 26 rats underwent resection of the brachial and axillary lymph nodes (BLNs and ALNs) and were administered 20 Gy of radiation to the surgical site following clinical scenarios associated with the development of BCRL (Fig. S1). One week after model induction, animals were evaluated for successful lymphedema formation based on the occurrence of swelling and abnormalities in lymphatic drainage. Two animals did not develop the required phenotype and were excluded before randomization. The remaining 24 rats with successfully induced lymphedema were randomly allocated to the untreated control group (CTRL), low-intensity exercise group (LIE), or high-intensity exercise group (HIE), with eight rats initially assigned to each group. Rats in the LIE and HIE groups underwent their respective treadmill exercise protocols, whereas rats in the CTRL group received no exercise intervention. During the training period, two rats in the HIE group failed to adapt to the prescribed treadmill speed and consistently refused to exercise; therefore, they were excluded from the study. Consequently, 30 animals were included in the final analysis, which are NORM (n=8), CTRL (n=8), HIE (n=6), and LIE (n=8). The final cohort comprised 8 normal animals and 22 animals with successfully established lymphedema, of which 14 received exercise intervention (Fig. S2).

### Exercise intervention and assessment schedule

The exercise intervention was conducted using an animal treadmill equipment (JD-FT-201; Jeungdo Bio & Plant Co., LTD., Seoul, Republic of Korea) that allowed each animal to exercise at the same speed and in the same environment while confined to a separate track. A 1-week period of low-speed treadmill habituation preceded the formal exercise intervention. This acclimatization procedure was performed to reduce stress associated with the treadmill environment and to allow the animals to adapt to treadmill running before the intervention protocol. After completion of the habituation period, the HIE group underwent treadmill training at 20 m/min for 30 min per day for 5 consecutive days, whereas the LIE group underwent the same training protocol at 10 m/min. The sedentary CTRL group was transported to the same experimental environment and handled in the same manner as the exercise groups, but did not perform treadmill running during the formal intervention period^33^. A 2-day rest period followed the 5-day exercise intervention. Week 0 was defined as the first follow-up assessment after completion of the intervention and rest period. Static and dynamic fluorescence lymphangiography were performed at Weeks 0, 2, 4, and 6. Interstitial dye clearance was assessed across the intervention period, whereas tissues for histological analysis were collected after the final follow-up assessment. Regression analyses used waveform features obtained at Week 6.

### Assessment of upper-limb swelling, function, and static lymphatic drainage

Interstitial clearance was assessed by the reduction in Evans blue staining in the affected upper limb. Evans blue was administered into the distal limb before exercise intervention, and the residual blue-stained area was quantified after intervention using the color threshold in Fiji software (ImageJ 1.54f; NIH, Bethesda, MD)^36^. Because impaired lymphatic transport results in persistent interstitial dye retention, a reduction in stained area was interpreted as improved clearance. The clearance ratio was calculated by normalizing the total upper limb area below the incision line by dividing the area where the blue region appears. The formula for the clearance ratio was calculated as,

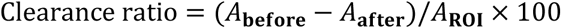

where *A* represents the retained blue-stained area. This analysis was used to assess the effect of exercise intervention on interstitial fluid clearance in the lymphedema-affected upper limb.

Upper-limb volume was estimated from standardized photographs using a conical-frustum approximation for the wrist-to-elbow region^18^. Forelimb grip strength was measured with a rodent grip-strength meter, and the mean of three valid trials was used for each animal. Dye administration, image-analysis procedures, limb-volume calculations, and grip-strength measurement conditions are detailed in the Supplemental Information.

### Static NIRF-ICGL and SWIR lymphangio-dynamics

Static NIRF-ICGL was used to assess lymphatic drainage pathways, DB, and tracer retention. DB was graded on an established ordinal scale from 0 to 5. Apparent lymphatic fluorescence signal width was estimated from transverse intensity profiles by Gaussian fitting and calculation of the full width at half maximum. This measurement described the width of the fluorescence signal rather than the anatomical vessel diameter, but changes in vessel diameter can be predicted using these fluorescence signals in LVs located in similar anatomical positions^37–39^.

At each imaging time point, wide-field NIR-I imaging was used to identify lymphatic drainage pathways, followed by SWIR recording (SWIR lymphangio-dynamic) from a selected collecting-vessel region of interest (ROI). Compared with the NIR-I imaging system, the SWIR system had a relatively narrow field of view, which limited its utility for evaluating global lymphatic drainage patterns across the entire upper limb. However, because SWIR imaging provides a higher signal-to-noise ratio and reduced background interference, it was advantageous for acquiring clear dynamic fluorescence signals from individual lymphangions (lymphatic units from one valve to the next) of LVs ^23,24^. For upper-limb lymphangio-dynamics, dynamic contractile signals were recorded from a distal ROI located approximately 10 mm proximal to the wrist. SWIR signals were acquired at 10 frames per second. After signal stabilization, lymphatic contractions were recorded for approximately 10 minutes. The acquired fluorescence intensity signals were extracted from the selected ROIs and subjected to denoising, baseline correction, and normalization using the developed automatic signal-processing software. Baseline wander was corrected using cubic spline interpolation, and the corrected signals were normalized to enable quantitative comparison of lymphatic contractile dynamics ^40,41^. Image processing was performed using Fiji ImageJ software. Signal processing, numerical computation, the fast Fourier transform (FFT) analysis, continuous wavelet transform (CWT) analysis, and visualization were conducted using GraphPad Prism 11 (GraphPad Software, Inc., San Diego, CA) and Python (version 3.12.13; Python Software Foundation).

### Histological assessment of tissue remodeling

After completion of longitudinal imaging and functional assessments, upper-limb tissues were harvested from anatomical regions corresponding to the imaging sites, fixed in 4% formaldehyde, paraffin-embedded, and sectioned at 5 μm. Hematoxylin and eosin (H&E) staining was used to assess subcutaneous tissue thickness and adipose remodeling, whereas Masson’s trichrome staining was used to evaluate collagen deposition. LV morphology was assessed by immunohistochemical staining for LYVE-1 and D2-40. Histological and immunohistochemical images were acquired by light microscopy and analyzed using Fiji. Detailed tissue-processing procedures, antibody information, and quantitative image-analysis methods are provided in the Supplemental Methods.

### Mathematical modeling of lymphatic contractile signal

The time-dependent SWIR fluorescence intensity (*I*) measured from a lymphatic ROI was represented as the sum of a slowly varying baseline, a series of contraction-associated transient events, and measurement noise. Based on these characteristics, we established a mathematical model for lymphatic contraction signals measurable by the SWIR system, as described below.

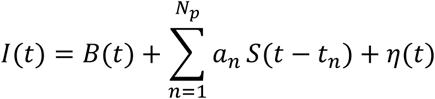

where *I*(*t*)is the measured fluorescence intensity at time *t*, *B*(*t*) is the slowly varying baseline component, *N_p_* is the number of detected contraction-associated events, *a_n_* is the amplitude of the *n*-th event, *S*(*t* − *t_n_*) is the normalized temporal waveform of an event occurring at time *t_n_*, and *η*(*t*) represents measurement noise and non-lymphatic signal fluctuations. The event waveform *S*(*t*) was normalized such that its maximum value was equal to 1, which is 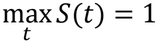. Accordingly, *a_n_* represents the fluorescence-amplitude change of the *n*-th pulsatile event relative to the estimated local baseline. The baseline-corrected lymphangio-dynamic waveform was defined as,

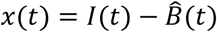

where *B̂*(*t*) denotes the baseline estimated using cubic B-spline interpolation. After baseline correction and denoising, the signal was expressed as,

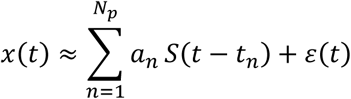

where *ε*(*t*)represents the residual signal component remaining after preprocessing. Eight parameters derived from waveforms *x*(*t*) were calculated to represent amplitude-related activity, rhythm organization, contraction frequency, and spectral contractile behavior: oscillation burden (*OB*), pump strength (*PS*), peak rate (*PR*), rhythm irregularity (*RI*), dominant frequency ( *f*_dom_), stasis (*ST*), contractile band power (*CB*), and rhythm disorder (*RD*). These features were selected to represent complementary aspects of lymphatic contractile behavior, including amplitude/pumping activity, rhythm organization, frequency characteristics, and spectral contractile composition (Fig. S5). Importantly, because absolute ICG fluorescence intensity can be affected by optical and acquisition-related factors, pump strength in these features was defined from the local time-resolved waveform rather than from static fluorescence intensity. It represented the relative prominence of pulsatile lymphatic signal changes within the selected collecting vessel (Tab. 1 and Tab. S1). Table S1 summarizes the waveform-derived features extracted from all animals, based on the formulas in Table 1.

**Table 1.** Detailed mathematical definitions of the 8 waveform-derived features.

| **Waveform Features** | **Definition** | **Domain** | **Formula** |
|---|---|---|---|
| **Oscillation burden**<br>***OB*** | Total oscillatory activity of the baseline-corrected fluorescence waveform per unit time | Time | $OB = \frac{A_S}{T} \sum_{n=1}^{N_p} \| a_n \|$<br>where, $A_S = \int_{-\infty}^{\infty} \| S(\tau) \| \, d\tau$ |
| **Pump strength**<br>***PS*** | Mean value of relative prominence in contraction-associated fluorescence events | Time | $PS = mean\left( \frac{1}{N_p} \sum_{n=1}^{N_p} a_n \right)$ |
| **Peak rate**<br>***PR*** | The number of detected contraction-related peaks per minute | Time | $PR = \frac{60N_p}{T}$ |
| **Rhythm irregularity**<br>***RI*** | Variability of contraction timing or beat-to-beat rhythm | Time | $RI = \frac{\sqrt{\frac{1}{M-1} \sum_{n=1}^{M} (\|P\|_n - \|\bar{P}\|)^2}}{\frac{1}{M} \sum_{n=1}^{N_p-1} \|P\|_n}$<br>where, *M* = *N<sub>p</sub>* − 1 |
| **Dominant frequency**<br>*f*<sub>dom</sub> | Major frequency component identified in the spectral domain | Frequency | *f*<sub>dom</sub> = arg *max* *P*(*f<sub>k</sub>*)<br>where, *P*(*f<sub>k</sub>*) =\| *X*(*ω<sub>k</sub>*) \|<sup>2</sup> |
| **Stasis**<br>***ST*** | Low-frequency drift or slow oscillatory component of the fluorescence signal | Frequency | $ST = \frac{\sum_{k:\, 0.01 \le f_k < 0.02} P(f_k)}{\sum_{k:\, 0.01 \le f_k \le 1.00} P(f_k)}$ |
| **Contractile band**<br>***CB*** | Spectral power within the physiological lymphatic contraction frequency band | Frequency | $CB = \frac{\sum_{k:\, 0.02 \le f_k \le 0.80} P(f_k)}{\sum_{k:\, 0.01 \le f_k \le 1.00} P(f_k)}$ |
| **Rhythm disorder**<br>***RD*** | Disorganized or pathological rhythm component of the waveform | Frequency | $RD = -\frac{\sum_{k=1}^{K} q_k \ln q_k}{\ln K}$<br>where, $q_k = \frac{P(f_k)}{\sum_{j=1}^{K} P(f_j)}$ |

### Principal component analysis of lymphangio-dynamic waveform features

PCA was performed to examine whether waveforms derived lymphangio-dynamic features could define latent functional phenotypes of lymphatic contractility using GraphPad Prism 11 and Python (version 3.12.13) performed using the scikit-learn library (version 1.8.0). Standardized waveform features were also summarized into domain-level scores to improve biological interpretability and to reduce the number of parameters suitable for the sample size (Tab. S2). The domain scores were defined as the following formula.

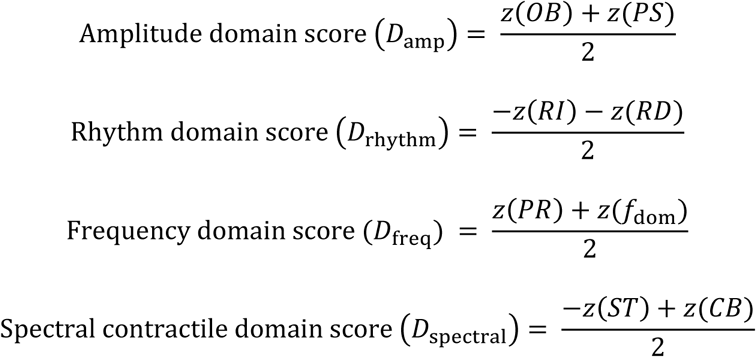

A three-domain lymphangio-dynamic recovery index (LRI) was used as the primary composite index:

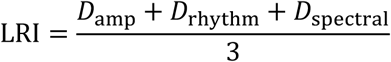

The frequency domain was retained as a secondary domain but was excluded from the primary LRI because the biological direction of frequency change may be context-dependent in lymphatic dysfunction. Specifically, increased frequency may reflect recovery of active lymphatic pumping in some conditions, whereas compensatory high-frequency, low-amplitude, or arrhythmic activity may also occur under pathological loading.

To assess whether the PCA-derived feature space contained group-discriminative information, a PCA-LDA was performed using the first four principal components. Model performance was evaluated using LOAOCV. In each cross-validation fold, preprocessing, PCA fitting, and LDA model training were performed using only the training animals, and the held-out animal was then projected into the trained PCA-LDA space for estimation. This fold-wise strategy was used to reduce information leakage ^42^. Statistical significance of classification performance was assessed using permutation testing with 1,000 random labels.

### Internal cross-validated multivariate modeling

Supervised regression analyses used lymphangio-dynamic waveform features acquired at the final 6-week follow-up to evaluate their associations with functional and histological outcomes. Histological outcomes were measured in tissues collected after the final follow-up assessment. The interstitial clearance ratio was assessed at the beginning of the follow-up period; therefore, its association with the Week 6 waveform phenotype was interpreted as a relationship between early clearance and later lymphatic functional state. Three input representations were evaluated: the composite LRI, the three primary physiological domain scores (amplitude, rhythm, and spectral contractile), and the full eight-feature waveform matrix. Outcomes included interstitial clearance, grip strength, subcutaneous thickness, upper-limb volume, lymphatic-vessel area, and MT staining area ratio. Candidate models included linear regression, Ridge regression, and ElasticNet regression. All performance estimates were obtained using LOAOCV in Python (version 3.12.13) with scikit-learn (version 1.8.0). Within each fold, feature standardization and calculation of domain scores and LRI were performed using training animals only and then applied to the held-out animal, thereby preventing preprocessing leakage.

Hyperparameters were prespecified rather than optimized by grid search; Ridge regularization was fixed at *α*=1.0 and ElasticNet at *α*=0.05 with an L1 ratio of 0.5. This conservative strategy was selected because the modest cohort was intended for physiological proof-of-concept analysis rather than optimized predictive-model development, for which nested hyperparameter tuning would introduce substantial model-selection variance.

Cross-validated performance was summarized using *R*^2^, RMSE, MAE, and observed-versus-predicted correlations using mainly GraphPad Prism 11 and the results was verified once more using Python software (version 3.12.13) with SciPy (version 1.17.0). Intercept-only and known-group-mean LOAOCV estimators were included as reference baselines to distinguish waveform-derived predictive structure from between-group separation. Fold-wise SHAP analysis of the fixed three-domain Ridge models was used to quantify the relative contribution of the physiological domains. Detailed model equations, performance metrics, hyperparameter specifications, and SHAP calculations are provided in the Supplemental Methods.

### Statistical analysis

Continuous data are presented as mean±SD, and group sizes are reported as numbers of animals. Between-group comparisons used one-way ANOVA with Tukey-adjusted comparisons or nonparametric procedures, as appropriate. Group differences in LRI were assessed using the Kruskal–Wallis test. Longitudinal outcomes were analyzed using mixed-effects models with animal included as a random effect. Associations were evaluated using Pearson or Spearman correlation coefficients, with Benjamini–Hochberg adjustment for multiple correlation tests. All tests were two-sided, with statistical significance defined as P<0.05. Additional statistical details are provided in the Supplemental Methods. Computations were performed using GraphPad Prism 11 and double verification was performed using Python software (version 3.12.13).

## Results

### Exercise improves interstitial clearance and limb function

Of the 26 rats subjected to lymphatic injury and irradiation, 24 met the predefined criteria for successful lymphedema induction (92.3%), whereas two were excluded because lymphedema was not successfully established. In the upper-limb models, the volume of the upper limb was increased, averaging 26% compared to the unaffected limbs on the other side. The final analysis therefore included 30 animals, which are NORM (n=8), CTRL (n=8), HIE (n=6), and LIE (n=8), comprising eight normal animals and 22 animals with established lymphedema. At model confirmation, affected limbs showed a mean volume increase of 26% relative to contralateral limbs, and all included lymphedema animals had a DB grade of at least 2 initially^43^.

Early postintervention Evans blue clearance was greater in HIE (62.49±7.05%) than in CTRL (15.14±1.95%) or LIE (28.88±5.98%; Fig. 1B and 1C). Limb swelling persisted in CTRL during follow-up, whereas both exercise groups showed lower mean limb volumes. At Week 6, volumes were 1666.3±96.8 mm³ in CTRL, 1323.1±63.5 mm³ in HIE, and 1452.6±67.4 mm³ in LIE (Fig. 1D). Grip strength was higher in HIE than in CTRL (9.28±0.71 versus 7.62±1.63 N; Tukey-adjusted *p*=0.037). LIE did not differ significantly from CTRL (8.54±0.35 N; *p*=0.332; Fig. 1E).

**Figure 1.**
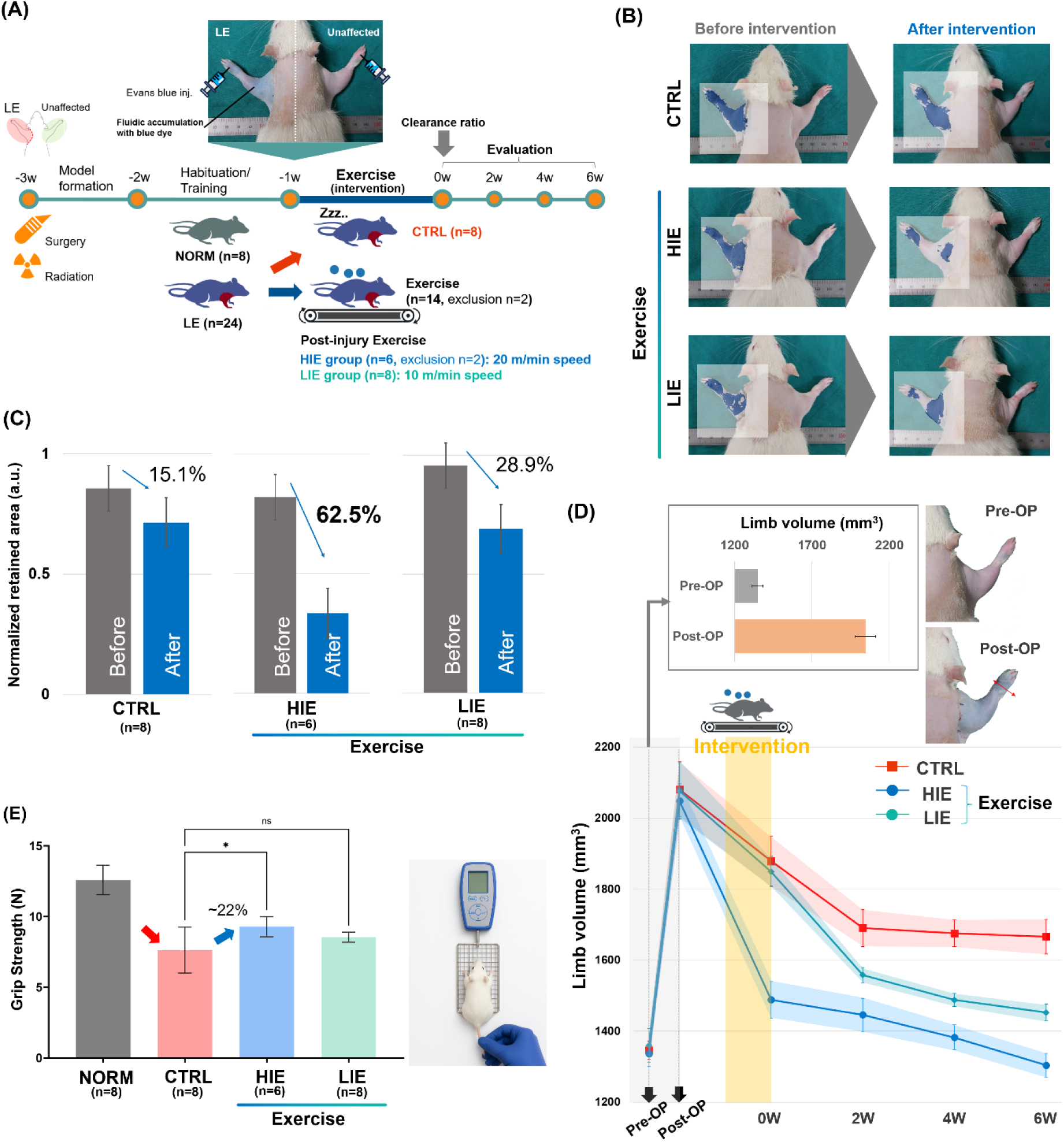
Establishment of the upper-limb lymphedema model and exercise-associated changes in macroscopic functional outcomes. (A) Schematic illustration of the experimental design. A total of 34 rats were used for the experiment. Eight rats were assigned to the normal group (NORM) without lymphedema induction or exercise intervention. The 24 lymphedema-induced animals were initially randomized to the untreated lymphedema control (CTRL), high-intensity exercise (HIE), or low-intensity exercise (LIE) groups (n=8 each). Two HIE animals were subsequently excluded because they failed to adapt to the prescribed treadmill speed. The final analysis included NORM (n=8), CTRL (n=8), HIE (n=6), and LIE (n=8). HIE and LIE animals exercised at 20 and 10 m/min, respectively, for 30 min/day on five consecutive days. Static NIRF-ICGL and dynamic SWIR imaging were performed at Weeks 0, 2, 4, and 6. (B) Representative Evans blue images showing retained interstitial dye in the affected upper limb before and after the intervention. HIE showed the greatest reduction in retained blue-stained area, whereas CTRL showed persistent dye retention and LIE showed an intermediate response. (C) Quantification of Evans blue clearance. Mean clearance ratios were 15.14±1.95% in CTRL, 62.49±7.05% in HIE, and 28.88±5.98% in LIE. (D) Longitudinal changes in upper-limb volume. Limb volume increased after lymphedema induction and remained elevated in CTRL. Both exercise groups showed progressive volume reduction, with HIE showing the lowest mean volume among the lymphedema groups at Week 6. The inset shows representative preoperative and postoperative limbs and the increase in limb volume following model induction. (E) Forelimb grip strength. Mean grip strength was lower in CTRL than in NORM. HIE showed a 21.7% increase compared with CTRL, whereas the increase in LIE was not statistically significant. Data in C–E are presented as mean±SD. Statistical comparisons were performed using one-way ANOVA followed by Tukey’s multiple-comparison test, and longitudinal limb-volume data were evaluated using a linear mixed-effects model. *p<0.05; ns, not significant.

### Change in DB-like fluorescence retention and static lymphatic signal broadening

Static lymphangiography showed linear drainage pathways without DB in NORM, corresponding to a DB score of 0, and abnormal fluorescence spreading/retention in lymphedematous limbs, including splash, stardust, and diffuse, focal fluorescence retention patterns, corresponding to DB scores ranging from 1 to 5 (Fig. 2A-i) based on a previous study for the NIRF-ICGL grading system ^33,35,43^. Group-summed DB scores remained highest in CTRL, lowest in HIE, and intermediate in LIE during follow-up (Fig. 2A-ii). The CTRL group showed consistently higher DB scores across all time points and showed the highest score at 6 weeks. In contrast, the HIE group showed low DB scores throughout follow-up. The LIE group showed intermediate DB scores compared with the CTRL and HIE groups.

**Figure 2.**
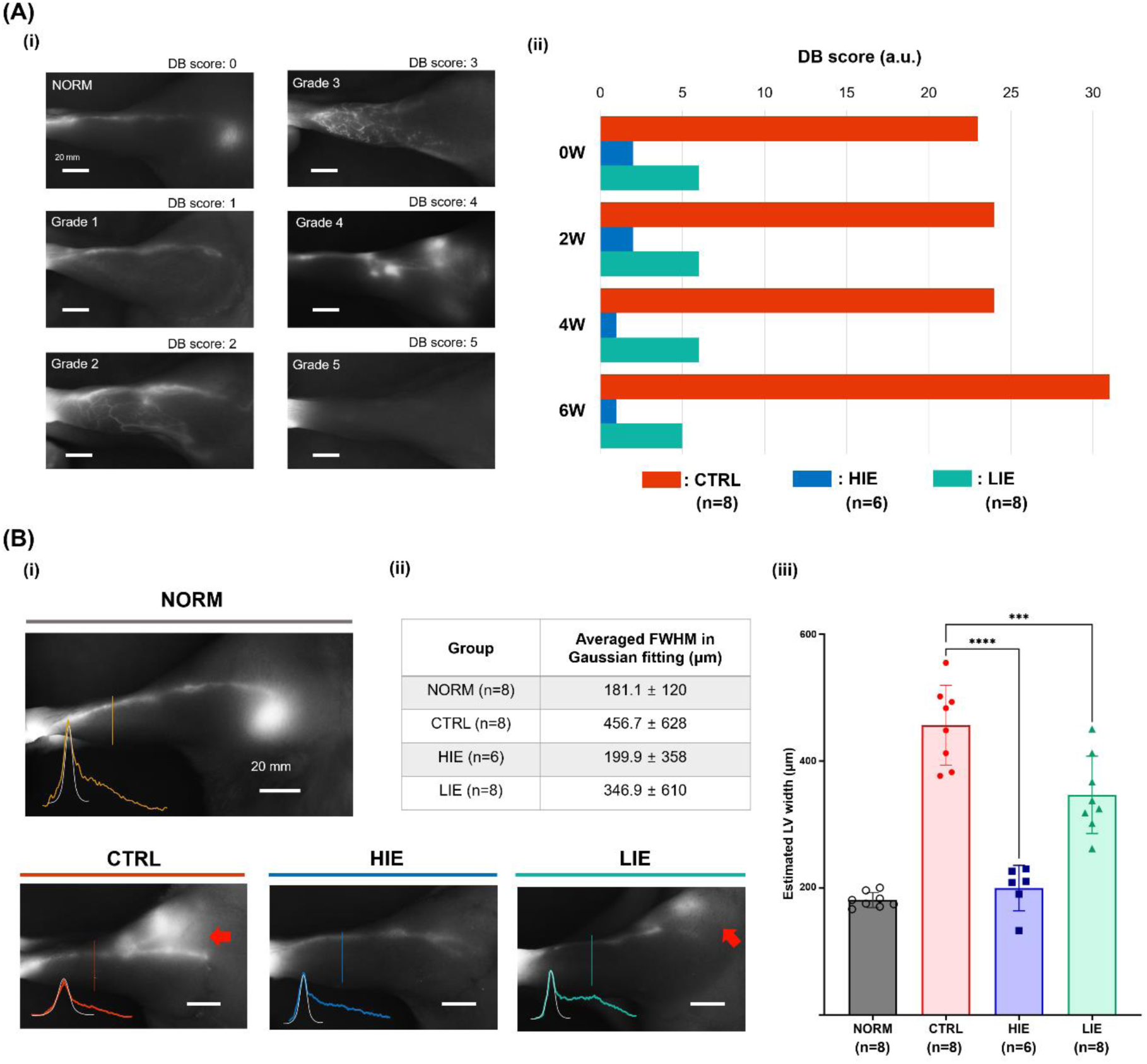
Quantification of static NIRF-ICGL to assess dermal backflow-like fluorescence retention and static lymphatic fluorescence signal broadening. (A) Static NIRF-ICGL assessment of dermal backflow (DB). (i) Representative fluorescence patterns corresponding to DB scores from 0 to 5. NORM showed a linear drainage pattern without DB, whereas increasing scores represented progressively abnormal lymphatic spreading, retention, and loss of a linear vessel pattern. Scale bars, 20 mm. (ii) Group-summed DB scores in CTRL (n=8), HIE (n=6), and LIE (n=8) at Weeks 0, 2, 4, and 6. CTRL showed persistently greater DB-like fluorescence retention, HIE showed consistently lower DB severity, and LIE showed an intermediate pattern. Because the values represent group sums and group sizes differed, this panel is presented descriptively and was not used for inferential group comparison. (B) Quantification of static lymphatic fluorescence signal width or estimated lymphatic vessel (LV) width. (i) Representative NIRF-ICGL images and transverse fluorescence-intensity profiles. LV width was estimated as the full width at half maximum (FWHM) obtained from Gaussian fitting. Insets show the measured fluorescence profile and corresponding Gaussian fit. (ii) Group mean FWHM values were 181.1 μm in NORM, 456.7 μm in CTRL, 199.9 μm in HIE, and 346.9 μm in LIE. (iii) Animal-level distributions of the FWHM-derived signal width. CTRL showed significantly greater fluorescence signal width than HIE (****p<0.001) and LIE (***p<0.005), whereas HIE values approached those of NORM. Estimated LV width in this analysis represents the apparent width of the lymphatic fluorescence signal and should not be interpreted as a direct histological measurement of anatomical vessel diameter. Data are presented as mean ± SD. Statistical comparisons were performed using one-way ANOVA with Tukey’s post hoc.

LV broadening in NIRF-ICGL was further quantified using line-profile analysis and Gaussian fitting of the lymphatic fluorescence profiles (Fig. 2B-i). The averaged full width at half maximum was 181.1±12.0 μm in the NORM group, 456.7±62.8 μm in the CTRL group, 199.9±35.8 μm in the HIE group, and 346.9±61.0 μm in the LIE group (Fig. 2B-ii). Quantitative analysis showed that the CTRL group had a significantly greater LV width in NIRF-ICGL than the NORM group. The HIE group showed a significantly lower signal width than the CTRL group, with a mean value close to that of the NORM group. The LIE group also showed a lower signal width than the CTRL group, although the mean value remained higher than those of the NORM and HIE groups (Fig. 2B-iii). LV width in this analysis defined the estimated LV diameter derived from line-profile FWHM analysis of fluorescence signal width, rather than the anatomical vessel diameter.

### SWIR lymphangio-dynamic waveform activity

We next examined the temporal behavior of fluorescence signals within collecting lymphatic vessels in SWIR lymphangio-dynamics. SWIR imaging resolved local pulsatile activity along the identified drainage pathways (Fig. 3A-i,ii). Fluorescence line-profile analysis was used to identify the lymphangion in SWIR for time-series waveform extraction (Fig. 3A-iii). The representative NORM waveform showed repetitive pulses (Fig. 3B-i) and a distinct spectral peak near 0.04 Hz in the frequency spectra (Fig. 3B-ii). Wavelet analysis showed persistent activity around this frequency throughout the recording (Fig. 3C). The CTRL group showed sparse and irregular fluorescence intensity fluctuations in the time-domain trace, with weak and broadly distributed spectral features in the FFT spectrum (Fig. 3D-i). In contrast, the HIE group showed repetitive pulsatile intensity changes throughout the recording period, and FFT analysis showed a restoration of a distinct dominant frequency peak near 0.04 Hz (Fig. 3D-ii). The LIE group showed detectable oscillatory activity, but the waveform pattern was more intermittent, and the FFT spectrum was broader and less sharply defined than that of the HIE group (Fig. 3D-iii). Time-frequency analysis (CWT) showed corresponding group-dependent patterns. The CTRL group showed weak and discontinuous spectral power over the recording period. The HIE group showed sustained spectral power around approximately 0.04 Hz, whereas the LIE group showed intermittent spectral power over a broader frequency range (Fig. 3E). These representative waveforms, FFT, and CWT results showed that the dynamic lymphatic signal pattern differed among the CTRL, HIE, and LIE groups.

**Figure 3.**
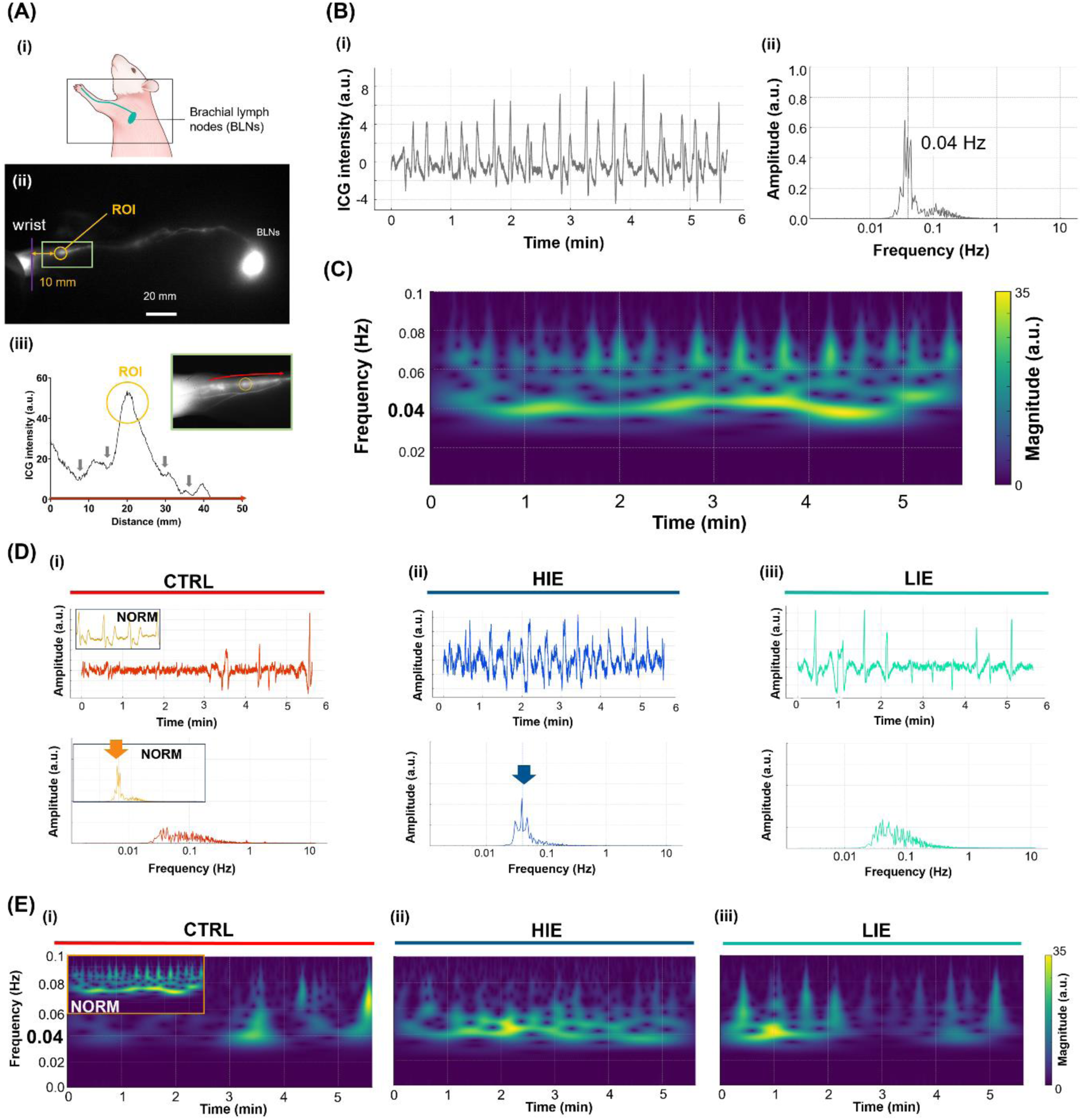
Representative SWIR lymphangio-dynamic analysis in each group. (A) SWIR lymphatic imaging and local waveform extraction. (i) Schematic illustration of the upper-limb collecting lymphatic pathway toward the brachial lymph node (BLN). (ii) Representative short-wave infrared (SWIR) fluorescence image showing the region of interest (ROI) positioned on a visible collecting lymphatic vessel approximately 10 mm proximal to the wrist. Scale bar, 20 mm. (iii) Spatial fluorescence-intensity profile used to identify the local vessel ROI and extract a time-resolved waveform from a single lymphangion. The shading indicated by the gray arrows is caused by lymphatic valves. (B) Representative lymphangio-dynamic signal from NORM. (i) Baseline-corrected time-domain ICG fluorescence waveform showing repetitive pulsatile activity throughout the recording period. (ii) Fast Fourier transform (FFT) spectrum showing a distinct dominant-frequency component near 0.04 Hz. (C) Continuous wavelet transform (CWT) scalogram of the representative NORM waveform, showing sustained time–frequency power around the dominant contractile-frequency range. (D) Representative time-domain waveforms and corresponding FFT spectra from the lymphedema groups. (i) CTRL showed sparse and irregular fluctuations and weak, broadly distributed spectral activity, which the NORM inset is provided as a reference. (ii) HIE showed repetitive pulsatile fluctuations and restoration of a distinct dominant-frequency component near 0.04 Hz. (iii) LIE showed detectable but intermittent oscillatory activity and a broader spectral distribution. (E) Representative CWT scalograms from CTRL, HIE, and LIE. CTRL showed weak and discontinuous time–frequency power, HIE showed relatively sustained activity within the dominant contractile-frequency range, and LIE showed intermittent activity over a broader frequency range. The NORM inset is provided as a reference.

Taken together, the observed waveform patterns suggest a conceptual transition from repetitive and spectrally organized lymphatic activity toward lower-amplitude, intermittent, and disorganized activity as lymphatic dysfunction becomes more pronounced. In this conceptual framework, reductions in oscillation burden, pump strength, and contractile-band activity occur together with increased rhythm irregularity, spectral disorder, and stasis-related low-frequency power (Fig. S6). Because frequency-domain changes were not consistently directional across the present cohort, this illustration should not be interpreted as evidence of a monotonic slowing of lymphatic contraction or as a longitudinal prediction of disease progression.

### Multivariate analysis of lymphangio-dynamic functional phenotypes

We then quantified these waveform differences across the cohort. Multivariable waveform profiles placed HIE animals near NORM, separated CTRL from these groups, and positioned LIE in an intermediate region (Figure 4A). The first 2 principal components explained 81.5% of feature variance (PC1, 60.0%; PC2, 21.5%). PC1 represented an opposing pattern between oscillatory/contractile activity and rhythm disorganization/stasis. Oscillation burden (*OB*), pump strength (*PS*), and contractile-band power (*CB*) were positioned on one side of this axis, whereas rhythm irregularity (*RI*), rhythm disorder (*RD*), and stasis (*ST*) were positioned in the opposite direction. PC2 was primarily associated with frequency-related parameters, particularly peak rate (*PR*) and dominant frequency (*f*_dom_). The NORM and HIE animals were predominantly distributed toward the region associated with greater oscillatory and contractile activity, whereas CTRL animals were shifted toward the region associated with increased rhythm disorganization and stasis. LIE animals occupied an intermediate region between the untreated and more recovered phenotypes.

**Figure 4.**
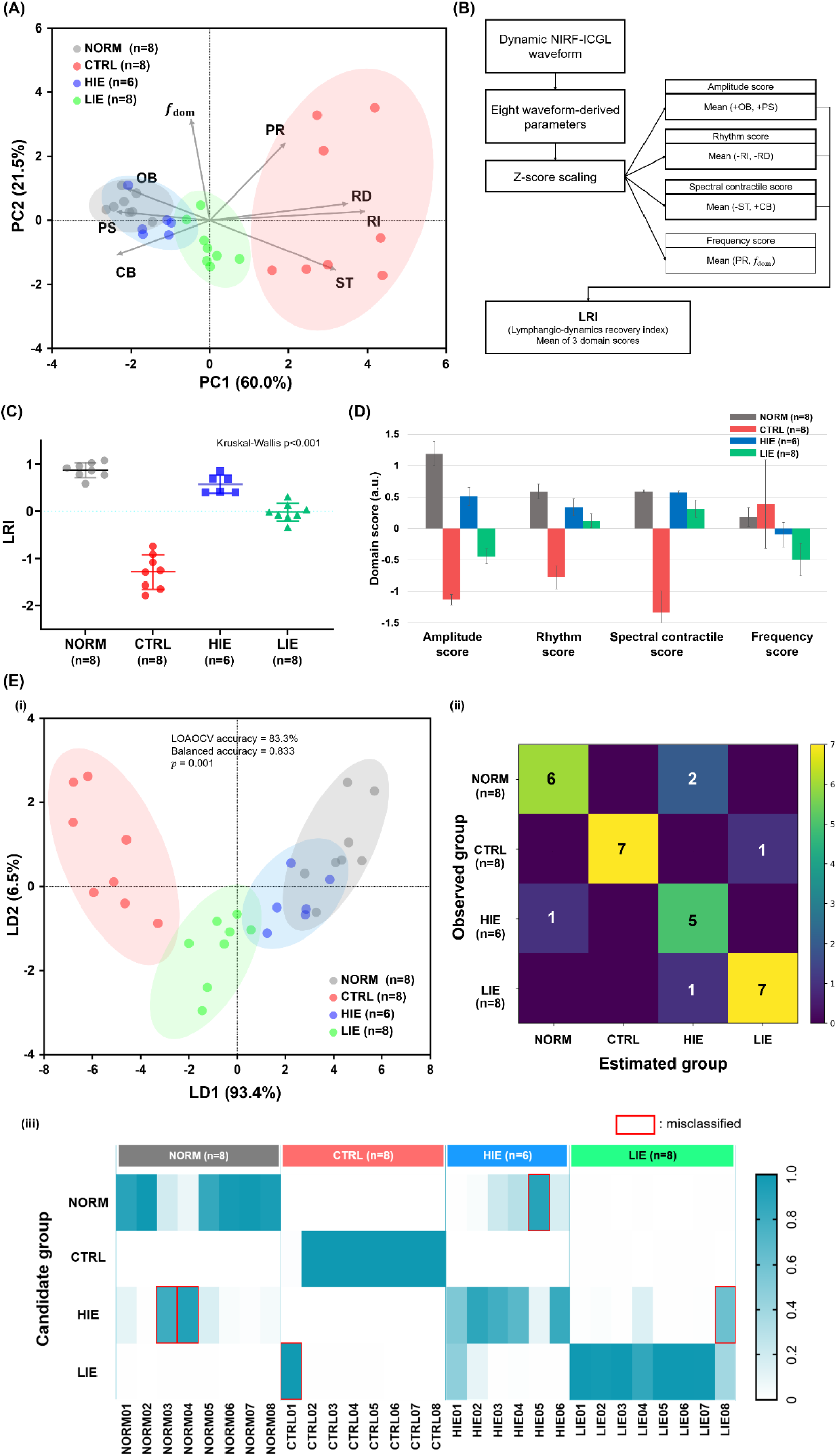
PCA and PCA-LDA analysis between interpretable functional domains and waveform-derived lymphangio-dynamic features. (A) PCA biplot of eight z-standardized waveform-derived features from NORM (n=8), CTRL (n=8), HIE (n=6), and LIE (n=8). PC1 and PC2 explained 60.0% and 21.5% of the total variance, respectively. Loading vectors indicate the direction and relative contribution of oscillation burden (*OB*), pump strength (*PS*), rhythm irregularity (*RI*), rhythm disorder (*RD*), stasis (*ST*), contractile-band activity (*CB*), peak rate (*PR*), and dominant frequency ( ***f*_dom_**). PC1 primarily represented an opposing pattern between oscillatory/contractile activity and rhythm disorganization/stasis, whereas PC2 was more strongly associated with frequency-related variation. (B) Workflow for constructing four physiological domain scores and the lymphangio-dynamic recovery index (LRI). Eight waveform-derived features were standardized using z-score scaling. The primary LRI was calculated as the mean of the amplitude, rhythm, and spectral contractile scores. The frequency score was retained as a secondary descriptor but was excluded from the primary LRI because its physiological direction may be context dependent. (C) The three-domain LRI in each group. Mean LRI values were positive in NORM and HIE, markedly negative in CTRL, and centered near zero in LIE. The overall group difference was significant (Kruskal–Wallis, p<0.001). (D) Group-level amplitude, rhythm, spectral contractile, and frequency scores. The amplitude, rhythm, and spectral contractile domains showed coordinated recovery-oriented patterns in NORM and HIE, opposite patterns in CTRL, and generally intermediate values in LIE. The frequency score showed weaker and less consistent group separation. (E) PCA-LDA of lymphangio-dynamic phenotypes. (i) Descriptive canonical score plot generated using the first four principal components, which retained 93.9% of the total feature variance. LD1 and LD2 accounted for 93.4% and 6.5% of the discriminant variance, respectively. Classification performance was evaluated separately using leakage-controlled leave-one-animal-out cross-validation (LOAOCV), in which feature standardization, PCA fitting, and LDA training were repeated using only the training animals in each fold. LOAOCV correctly classified 25 of 30 animals, yielding an accuracy of 83.3%, balanced accuracy of 0.833, and permutation p=0.001. (ii) LOAOCV confusion matrix. Correct classifications were obtained for 6 of 8 NORM, 7 of 8 CTRL, 5 of 6 HIE, and 7 of 8 LIE animals. Rows represent observed groups, whereas columns represent estimated groups; the estimated column totals were 7, 7, 8, and 8 for NORM, CTRL, HIE, and LIE, respectively. (iii) Per-animal LOAOCV class-probability matrix. Columns represent held-out animals and rows represent candidate groups. Color intensity indicates the estimated class probability, and red boxes identify misclassified animals.

Amplitude, rhythm, and spectral domain scores were positive in NORM and HIE and negative in CTRL, with LIE generally showing intermediate values. The frequency score did not show a significant overall group difference (P=0.132; Fig. 4B). The LRI differed significantly among the experimental groups (Kruskal–Wallis, *p*<0.001; Fig. 4C). NORM animals showed the highest positive LRI values (0.872±0.160), whereas CTRL animals showed markedly negative values (−1.284±0.190). HIE animals exhibited positive LRI values of 0.573±0.180 approaching those of NORM animals, while LIE animals showed intermediate values centered near zero (−0.018±0.189). Consistent with the integrated LRI pattern, the amplitude, rhythm, and spectral contractile scores were positive in NORM and HIE animals and negative in CTRL animals (*p*=7.72×10⁻⁶ and 7.57×10⁻⁵). LIE animals generally showed intermediate domain scores ( *p* =2.21×10⁻⁴). In contrast, the frequency score showed less consistent directional separation among the groups, supporting its exclusion from the primary three-domain LRI (*p*=0.132; Fig. 4D).

To determine whether the waveform-derived feature space contained information sufficient to distinguish the experimentally induced lymphatic states, PCA-based linear discriminant analysis (PCA-LDA) was performed using the first four principal components, which together explained 93.9% of the total variance. In the descriptive canonical space, LD1 and LD2 accounted for 93.4% and 6.5% of the discriminant variance, respectively (Fig. 4E-i). Leakage-controlled LOAOCV correctly classified 25 of 30 animals, yielding an accuracy of 83.3%, balanced accuracy of 0.833, and macro-F1 score of 0.831. Performance was significantly greater than that obtained with 1,000 randomly permuted group labels (*p*=0.001). Correct classifications were obtained for 6 of 8 NORM, 7 of 8 CTRL, 5 of 6 HIE, and 7 of 8 LIE animals (Fig. 4E-ii). The LOAOCV class-probability matrix further demonstrated the distribution of candidate-group probabilities for each held-out animal. Most correctly classified CTRL and LIE animals showed high estimated probabilities for their observed groups (Fig. 4E-iii).

### Subcutaneous thickening, adipose enlargement, LV dilation, and collagen deposition

Histological analysis was performed to evaluate tissue remodeling after upper-limb lymphedema induction and exercise intervention. H&E-stained sections showed increased SC thickness in the CTRL group compared with the NORM group (Fig. 5A-i). Quantitative analysis showed that SC thickness was significantly higher in the CTRL group than in the NORM group (\*\*\*\**p*<0.001). The HIE group showed significantly lower SC thickness than the CTRL group (\*\**p*<0.01), whereas the LIE group did not differ significantly from the CTRL group (ns, *p*=0.4939). SC thickness remained higher in both exercise groups compared with the NORM group, with significant differences observed for NORM versus HIE (\**p*<0.05) and NORM versus LIE (\*\*\*\**p*<0.001). The difference between the HIE and LIE groups was also statistically significant (\**p*<0.05; Fig. 5A-ii).

**Figure 5.**
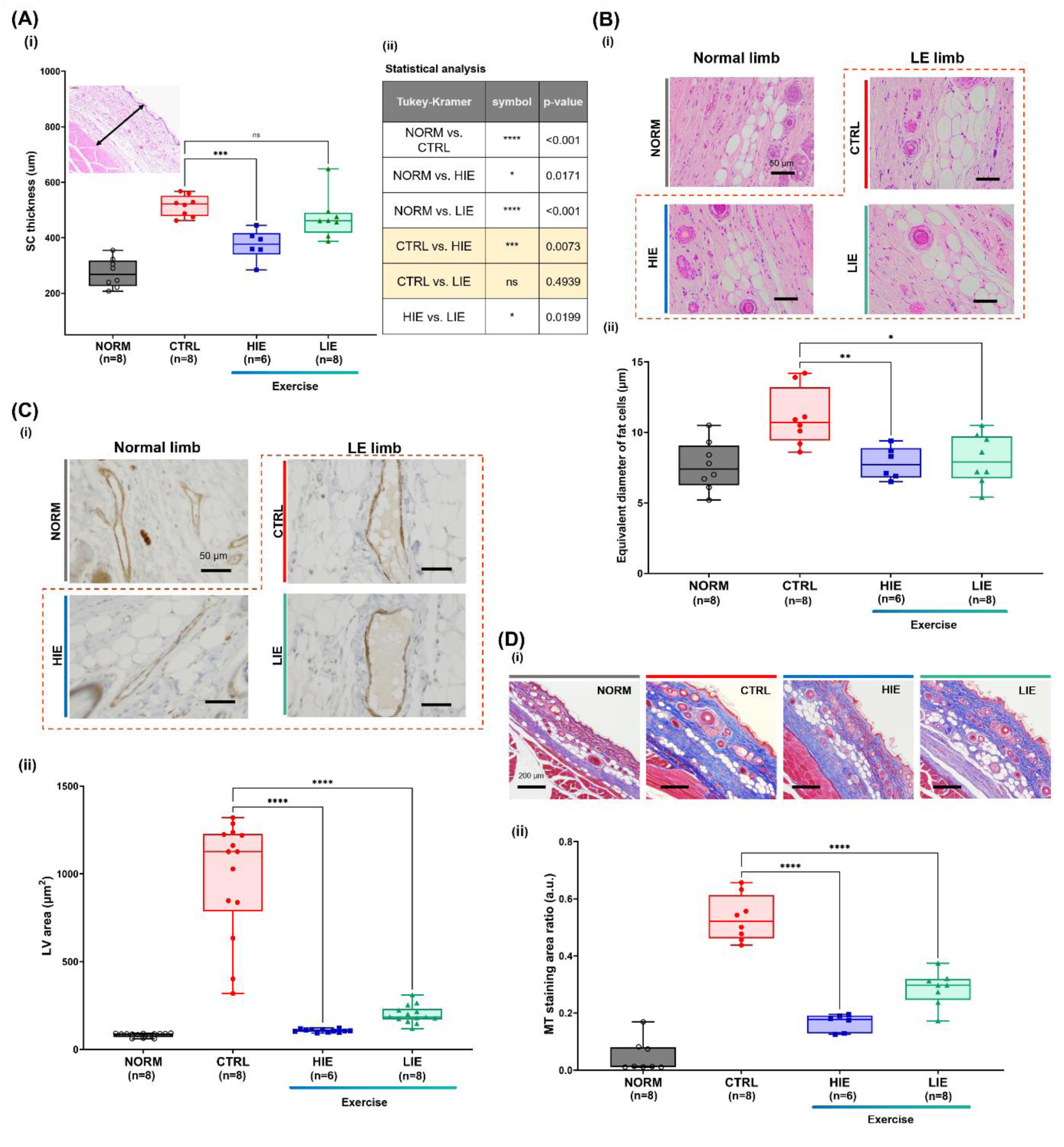
Changes of subcutaneous thickening, adipose enlargement, lymphatic vessel dilation, and collagen deposition in NORM, CTRL, and exercise groups (HIE and LIE). (A) Histological assessment of subcutaneous (SC) tissue thickness. (i) Representative H&E-stained section illustrating the measurement of SC thickness. (ii) Distributions of SC thickness in NORM (n=8), CTRL (n=8), HIE (n=6), and LIE (n=8), together with the corresponding pairwise Tukey’s multiple-comparison results. SC thickness was markedly increased in CTRL compared with NORM and was reduced in HIE compared with CTRL. LIE did not differ significantly from CTRL. (B) Assessment of adipose remodeling. (i) Representative H&E-stained images of SC adipose tissue. CTRL showed enlarged adipocyte-like spaces, whereas both exercise-treated groups showed less prominent adipose enlargement. (ii) Equivalent fat-cell diameter quantified in the upper-limb area. Equivalent diameter was significantly lower in HIE and LIE than in CTRL (**p<0.01 and *p<0.05, respectively). (C) Assessment of lymphatic vessel (LV) remodeling. (i) Representative immunohistochemical images of LYVE-1/D2-40-positive lymphatic structures. CTRL showed markedly dilated and irregular LV profiles. (ii) LV area inside the stained lines in each group. LV area was significantly lower in HIE and LIE than in CTRL (both ****p<0.001). (D) Evaluation of fibrotic remodeling. (i) Representative Masson’s trichrome (MT)-stained sections showing collagen-positive tissue in blue. (ii) MT staining area ratio calculated as the collagen-positive area divided by the total tissue area. Collagen-positive area was significantly lower in HIE and LIE than in CTRL (both ****p<0.001). Data are presented as mean ± SD. Statistical comparisons were performed using one-way ANOVA with Tukey’s post hoc test. *p < 0.05, **p < 0.01, ***p < 0.005, ****p < 0.001, and ns is not significant.

Representative H&E images showed enlargement of adipocyte-like spaces in the SC tissue of the CTRL group compared with the NORM group (Fig. 5B-i). Fat cell equivalent diameter was greater in CTRL than in both exercise-treated groups. Compared with CTRL, equivalent diameter was significantly lower in HIE (\*\**p*<0.01) and LIE (\**p*<0.05; Fig. 5B-ii).

We assessed LV remodeling by quantifying LV area in histological sections. Representative D2-40 images showed enlarged LV profiles in the CTRL group compared with the NORM group (Fig. 5C-i). Quantitative analysis showed a marked increase in LV area in the CTRL group. Both HIE and LIE groups showed significantly lower LV area than the CTRL group (**** *p* <0.001 for both comparisons; Fig. 5C-ii).

Collagen deposition was evaluated using MT staining. Representative MT-stained sections showed stronger collagen-positive staining in the CTRL group than in the NORM group (Fig. 5D-i). Quantification of the MT staining area ratio showed an increased collagen-positive area fraction in the CTRL group. Both HIE and LIE groups showed significantly lower MT staining area ratios than the CTRL group (\*\*\*\**p*<0.001 for both comparisons; Fig. 5D-ii).

### Evaluation of lymphangio-dynamic domains using a machine-learning algorithm

Using the prespecified three-domain Ridge model (α=1.0), leave-one-animal-out cross-validated estimates agreed with the observed clearance ratio (*R*²=0.869, RMSE=11.31) and MT staining area ratio (*R*²=0.817, RMSE=0.0822; permutation p=0.001 for both; Fig. 6A). The 3-domain Ridge model substantially outperformed the intercept-only baseline for both primary outcomes. However, the leave-one-animal-out known-group-mean baseline showed higher performance than the waveform model for clearance ratio (*R*²=0.972 versus 0.869; NRMSE=0.062 versus 0.135) and MT staining area ratio (*R*²=0.884 versus 0.817; NRMSE=0.101 versus 0.127). Thus, the waveform model captured the experimentally induced state spectrum but did not provide additional individualized estimation beyond known group membership for these outcomes (Fig. 6B). Normalized mean absolute SHAP values showed that the amplitude domain contributed most strongly to clearance ratio (74.5%), SC thickness (81.5%), grip strength (75.6%), and MT staining area ratio (55.0%). The spectral contractile domain contributed most strongly to upper-limb volume (43.7%), whereas the rhythm domain contributed most strongly to LV area (57.0%; Fig. 6C). These normalized absolute values represent relative within-model importance and do not indicate the direction or causal effect of each domain. Because absolute SHAP values were normalized separately within each outcome, these values represent relative model importance and do not indicate the direction or causal effect of each domain.

**Figure 6.**
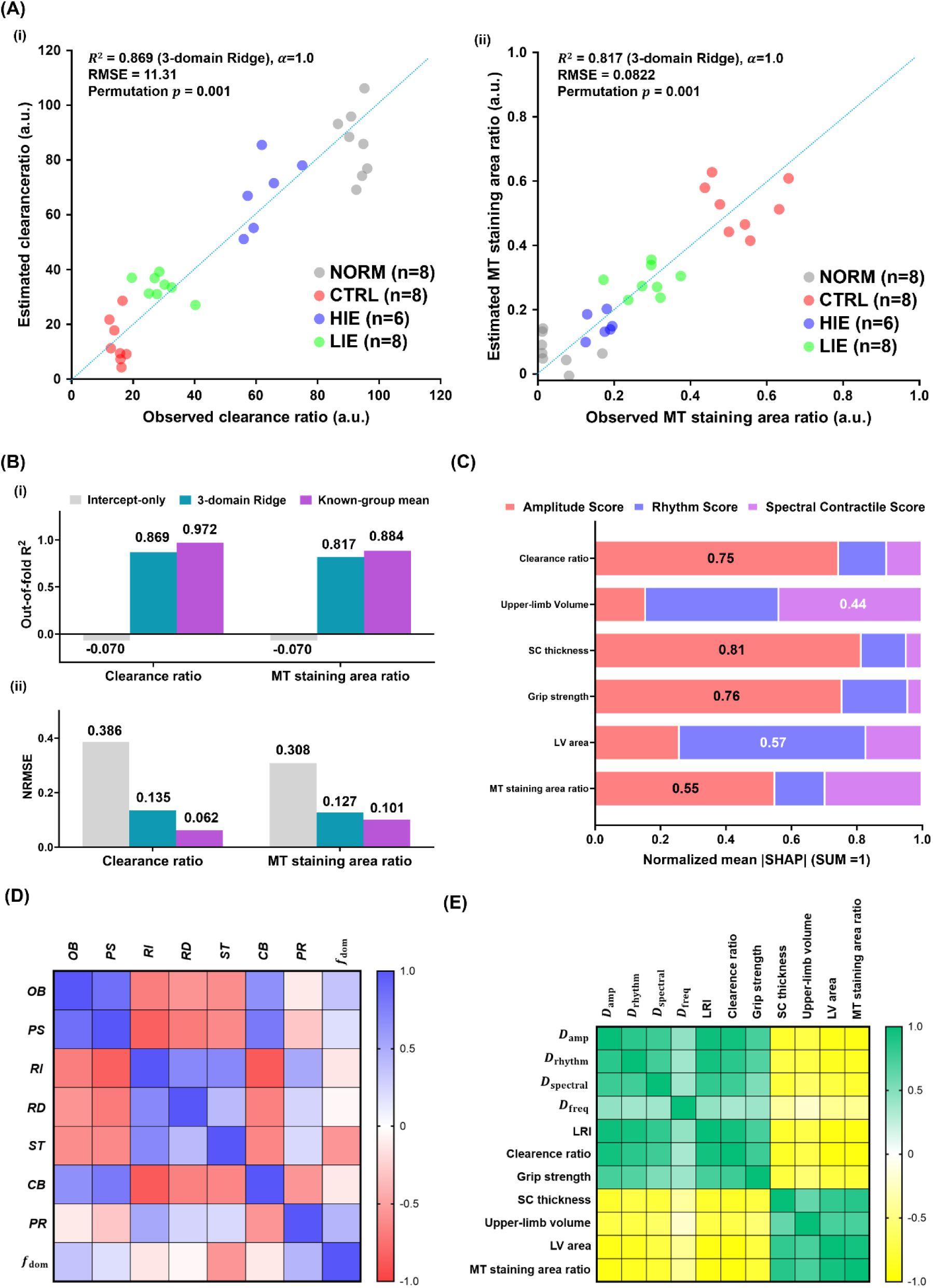
Cross-validated estimation of functional and histological states and model performance analysis. (A) Observed versus leave-one-animal-out cross-validated estimates obtained using the same three-domain Ridge model (*α* = 1.0) for both outcomes to facilitate comparison: (i) clearance ratio (*R*² = 0.869, RMSE = 11.31) and (ii) MT staining area ratio (*R*² = 0.817, RMSE = 0.0822). Each point represents one held-out animal and is colored according to experimental group. Outcome-specific best-performing models selected post hoc from the prespecified candidate models are reported separately in Table S3. Each point represents one held-out animal and is colored according to experimental group. The dotted diagonal line represents the identity line (***y*** = ***x***). For both outcomes, performance was greater than that obtained after 1,000 random permutations of the outcome values (p=0.001). All preprocessing and domain-score calculations were performed using only the training animals within each cross-validation fold. (B) Comparison of the 3-domain Ridge model with leave-one-animal-out baselines. (i) Out-of-fold ***R***² and (ii) normalized RMSE (NRMSE) for clearance ratio and MT staining area ratio. The intercept-only baseline estimated each held-out animal using the mean outcome of the remaining training animals. The known-group-mean baseline estimated each held-out animal using the mean of the remaining training animals from its known experimental group. The Ridge model substantially outperformed the intercept-only baseline but was outperformed by the known-group-mean baseline for both primary outcomes. (C) Relative contribution of 3-domain Ridge-model estimation of clearance ratio, upper-limb volume, SC thickness, grip strength, LV area, and MT staining area ratio. SHAP values were calculated separately within each LOAOCV fold. For each outcome, mean absolute SHAP values were normalized (three domains summed to 1). (D) Pearson correlation matrix of the eight waveform-derived features: *OB*, *PS*, *RI*, *RD*, *ST*, *CB*, *PR*, and *f*_dom_. Correlations were calculated across all 30 animals. Positive correlations are shown in blue, negative correlations in red, and values near zero in white. *OB*, *PS*, and *CB* formed a positively associated cluster, whereas *RI*, *RD*, and *ST* showed an opposing pattern. *PR* and *f*_dom_ formed a comparatively distinct frequency-related component. (E) Spearman correlation matrix showing associations among the four domain scores, the three-domain LRI, and independently assessed functional and histological outcomes. Outcomes included clearance ratio, grip strength, SC thickness, upper-limb volume, LV area, and MT staining area ratio. Correlations were calculated across all 30 animals. Positive correlations are shown in green, negative correlations in yellow, and values near zero in white. Higher amplitude, rhythm, spectral contractile, and LRI values were generally associated with greater clearance and grip strength and with lower SC thickness, upper-limb volume, LV area, and collagen-positive area ratio.

To examine the maximum internally cross-validated estimation performance obtainable from the prespecified candidate models, the model with the highest out-of-fold *R*² was identified post hoc for each biological outcome. The analyses were designed to estimate concurrently assessed functional and histological states from the imaging-derived lymphangio-dynamic phenotype rather than to forecast future disease progression. The highest performance was observed for clearance ratio using Ridge regression with the full 8-feature matrix (*R*²=0.875, RMSE=11.07, and MAE=9.18), followed by MT staining area ratio using 3-domain Ridge regression (*R*²=0.817, RMSE=0.0822, and MAE=0.0704) and upper-limb volume using LRI-based ElasticNet regression (*R*²=0.723, RMSE=81.84, and MAE=69.31). The best-performing models for SC thickness, grip strength, and LV area yielded *R*² values of 0.553, 0.546, and 0.483, respectively (Tab. S3). These values represent post hoc best performance among the prespecified candidate models and are distinct from the fixed 3-domain Ridge model used for the primary baseline comparison and domain-level SHAP interpretation.

Correlation analysis further demonstrated coherent organization among the eight waveform-derived parameters (Fig. 6D). *OB* and *PS* were positively associated with each other and with *CB* activity. In contrast, they were inversely related to *RI*, *RD*, and *ST*. *RI* and *RD* were positively associated with each other and with *ST*, supporting their interpretation as complementary indicators of disorganized lymphatic pumping. *PR* and *f*_dom_ formed a partially distinct frequency-related pattern, consistent with their comparatively independent contribution to the PCA feature space. At the domain level, the amplitude, rhythm, and spectral contractile scores were positively associated with one another, with the three-domain lymphangio-dynamic recovery index, and with favorable functional outcomes such as clearance ratio and grip strength (Fig. 6E, Tab. S4). Conversely, these recovery-oriented domains and the LRI were generally inversely associated with SC thickening, upper-limb volume, LV area, and MT staining area ratio. The pathological tissue outcomes were positively correlated with one another, indicating coordinated progression of swelling, tissue thickening, LV remodeling, and collagen deposition. The frequency domain showed weaker and less consistently directed associations with the functional and histological variables, further supporting its exclusion from the primary three-domain LRI.

Among individual waveform-derived features, *PS*, defined as the relative prominence of pulsatile lymphatic signal changes within the local waveform, showed the strongest correlations with clearance ratio, grip strength, dermal thickness, and MT staining area ratio. The Spearman correlation coefficients were 0.937 for clearance ratio, 0.785 for grip strength, −0.784 for SC thickness, and −0.878 for MT staining area ratio. *CB* showed the strongest correlation with upper-limb volume (*r*=−0.815), whereas *RI* showed the strongest correlation with LV area (*r*=0.742). These strongest feature–outcome associations remained significant after false discovery rate correction (Tab. S5).

## Discussion

This study demonstrates that the patterns of pulsatile lymphatic activity in collecting-lymphatic fluorescence signals provides an in vivo functional phenotype associated with both lymphatic transport and tissue remodeling in experimental lymphedema. Across experimental results, impaired clearance and greater collagen deposition were associated with weaker, less organized pulsatile activity, whereas exercise-treated animals exhibited more prominent and regular signals. Integrating pulse amplitude, rhythmic regularity, and spectral organization distinguished the experimental functional states and supported estimation of independently assessed biological outcomes. These findings connect local lymphatic dynamics with the broader functional and structural consequences of lymphatic injury.

The strong associations of amplitude-related features with clearance and collagen deposition suggest that pulse magnitude observes a biologically relevant dimension of lymphatic dysfunction. *PS* correlated positively with early interstitial clearance and inversely with terminal collagen deposition. Collecting lymphatic transport depends on effective filling and ejection during each contraction, with stroke volume determined by the interaction between contractile activity and loading conditions^7,8,44^. A physiological basis for fluorescence pulsatility is supported by the close correspondence between lymphatic fluorescence signals and simultaneously measured vessel diameter^38^. Moreover, Gousopoulos E *et al.* found that fluorescence-derived contraction amplitude declined during experimental lymphedema even when contraction frequency showed no significant change^45^. These observations provide a rationale for the prominent contribution of amplitude to the clearance model. Attenuation of pulsatile activity may reveal impaired lymphatic function that counting events alone does not measure. The association between reduced *PS* and increased collagen deposition further connects lymphatic dynamics to the tissue environment in which drainage occurs. Human lymphedema specimens show collagen accumulation within collecting LV walls, luminal narrowing, and a shift toward a synthetic smooth muscle phenotype^11^. Such remodeling could restrict cyclic vessel deformation and compromise filling and emptying. Lymphatic stasis (*ST* in this study), in turn, promotes inflammatory responses that contribute to fibrosis. Experimental depletion of CD4+ cells or inhibition of Th2 responses reduced fibrosis and improved lymphatic function, supporting a reciprocal relationship between transport impairment and tissue remodeling^20,46^. This interaction provides a biological explanation for the correspondence between attenuated fluorescence pulses and greater collagen burden. *PS* may therefore serve as a functional correlate of a disease state in which lymphatic transport failure and fibrotic remodeling develop together.

Rhythmic regularity and spectral organization added information about the persistence and consistency of pulsatile activity. The combination of intermittent pulses and dispersed spectral activity in untreated limbs is consistent with disruption of sustained local lymphatic function. Conversely, repetitive pulses with concentrated spectral activity in normal and HIE limbs indicate a more stable temporal pattern. Contraction frequency has a different physiological interpretation because it is sensitive to pressure and flow conditions^8,47^. Experimental flow oscillations can entrain lymphatic contractions, and our previous injury model showed increased signal frequency despite persistent drainage abnormalities^18,47^. These findings explain why frequency showed weaker and less consistent associations with biological outcomes in the present cohort. Recovery is therefore more coherently characterized by the magnitude and organization of pulsatile activity considered together.

The controlled-perturbation strategy provided an experimental framework for examining the multidimensional organization of lymphatic pumping across distinct functional states. In complex dynamical systems, appropriately designed perturbations can reveal system properties that may remain insufficiently observable under passive conditions, as recently demonstrated in a theoretical framework for neural system identification by Ogino M *et al*^27^. Although our exercise protocol was not designed for formal system identification, varying exercise intensity within a common lymphatic injury model generated distinguishable recovery phenotypes in which relationships between waveform-derived features and biological outcomes could be examined. The HIE group exhibited greater early clearance, more favorable lymphangiographic findings, reduced collagen deposition, and more organized lymphatic waveforms, whereas LIE generally showed an intermediate phenotype. These observations suggest that the multivariate waveform representation captures coordinated differences in lymphatic pumping organization across experimentally differentiated physiological states, rather than merely describing isolated changes in contraction amplitude or frequency. This interpretation is consistent with previous experimental evidence that postoperative exercise improves lymphatic drainage and with clinical evidence supporting appropriately prescribed resistance exercise in BCRL^28,29,33,48^. Nevertheless, exercise influences multiple intrinsic and extrinsic mechanisms, and the present findings do not identify the underlying governing dynamics, establish causal relationships among waveform components and tissue remodeling, or define a quantitative perturbation–response law. Rather, this approach provides a basis for characterizing how multidimensional lymphatic pumping phenotypes relate to functional impairment and pathological remodeling.

Integrating pulse amplitude, regularity, and spectral characteristics into the LRI provides a concise functional profile of local lymphatic activity. Previous fluorescence imaging studies have demonstrated pulsatile lymph transport in humans and changes in lymphatic activity after treatment or experimental injury^15,17,18^. The present study extends these observations by relating waveform characteristics to separately measured clearance, limb function, and tissue remodeling. The association with collagen deposition connects local lymphatic pulsatility to the tissue changes accompanying drainage impairment. These findings support lymphangio-dynamics as a functional complement to structural lymphangiography and provide a basis for repeated assessment of disease status and therapeutic responses in preclinical studies.

This study was limited to a small male-rat cohort, with two post-randomization exclusions in HIE. External validation remains necessary^49^, and the superior performance of the known-group-mean baseline indicates that additional individualized estimation beyond group membership has not been demonstrated. Clearance was assessed early after intervention, whereas the analyzed waveforms were obtained at Week 6, precluding conclusions about concurrent transport estimation or prospective prediction. *PS* remains an optical measure influenced by tracer properties and imaging conditions^19–21^, requiring calibration against mechanical contraction and volumetric lymph flow. Local recordings sample only part of the drainage network^8,50,51^, and regional collagen measurements cannot establish fibrosis of the imaged vessel or causal coupling between fibrosis and altered pulsatility. Measurement repeatability and the clinical applicability of the exercise protocol also require further evaluation.

Despite these limitations, our findings demonstrate that controlled biological perturbation combined with phenomenological waveform modeling enables multidimensional characterization of lymphatic functional states. The resulting waveform features capture coordinated differences in pumping organization that are associated with independently assessed drainage function and tissue remodeling. This approach provides an experimental framework for investigating complex lymphatic physiology through controlled perturbation and multivariate signal analysis, extending functional characterization beyond conventional structural lymphangiography.

## Acknowledgments

We thank the core facilities of the Comparative Pathology Laboratory and Animal Experiment Laboratory at the Convergence medicine research center (CREDIT), Asan Medical Center, for sharing their equipment, services, and expertise with us. This work was supported by National Research Foundation of Korea (NRF) (No. RS-2025-00515862 and No. RS-2024-00454894) and by Institute of Information & communications Technology Planning & Evaluation (IITP) grant funded by the Korea government(MSIT)” (No. RS-2025-25441324)

## Sources of Funding

National Research Foundation of Korea (NRF): No. RS-2025-00515862, No. RS-2024-00454894

Institute of Information & communications Technology Planning & Evaluation (IITP): No. RS-2025-25441324

## Data/Code Availability

The data that support the findings of this study are available from the corresponding author upon reasonable request. The computer code used during the current study is available from the corresponding author on reasonable request.

## Nonstandard Abbreviations and Acronyms

LV: lymphatic vessel
ML: machine learning
NIRF-ICGL: near-infrared fluorescence indocyanine green lymphangiography
ICG: indocyanine green
DB: dermal backflow
SWIR: short-wave infrared
PCA: principal component analysis
PCA-LDA: PCA-based linear discriminant analysis
LOAOCV: leave-one-animal-out cross-validated
ALNs: axillary lymph nodes
BLNs: brachial lymph nodes
ROI: region of interest
FFT: fast Fourier transform
CWT: continuous wavelet transform
SC: subcutaneous
OB: oscillation burden
PS: pump strength
PR: peak rate
RI: rhythm irregularity
*f*_dom_: dominant frequency
CB: contractile-band power/activity
ST: stasis/slow drift
RD: rhythm disorder
SHAP: Shapley Additive exPlanations

## References

1. Dayan, J. H., Ly, C. L., Kataru, R. P. & Mehrara, B. J. Lymphedema: Pathogenesis and Novel Therapies. Annu. Rev. Med. 69, 263–276 (2018).

2. Rockson, S. G., Keeley, V., Kilbreath, S., Szuba, A. & Towers, A. Cancer-associated secondary lymphoedema. Nat. Rev. Dis. Prim. 5, (2019).

3. Rockson, S. G. Advances in Lymphedema. Circ. Res. 128, 2003–2016 (2021).

4. DiSipio, T., Rye, S., Newman, B. & Hayes, S. Incidence of unilateral arm lymphoedema after breast cancer: a systematic review and meta-analysis. Lancet. Oncol. 14, 500–15 (2013).

5. Suami, H. Anatomical Theories of the Pathophysiology of Cancer-Related Lymphoedema. Cancers (Basel). 12, 1338 (2020).

6. Executive Committee of the International Society of Lymphology. The Diagnosis and Treatment of Peripheral Lymphedema: 2023 Consensus Document of The International Society of Lymphology. Lymphology 56, 133–151 (2023).

7. Zawieja, D. C. Contractile Physiology of Lymphatics. Lymphat. Res. Biol. 7, 87–96 (2009).

8. Scallan, J. P., Zawieja, S. D., Castorena-Gonzalez, J. A. & Davis, M. J. Lymphatic pumping: mechanics, mechanisms and malfunction. J. Physiol. 594, 5749–5768 (2016).

9. Lee, B. B. et al. IUA-ISVI consensus for diagnosis guideline of chronic lymphedema of the limbs. Int. Angiol. 34, 311–32 (2015).

10. Polomska, A. K. & Proulx, S. T. Imaging technology of the lymphatic system. Adv. Drug Deliv. Rev. 170, 294–311 (2021).

11. Mihara, M. et al. Pathological Steps of Cancer-Related Lymphedema: Histological Changes in the Collecting Lymphatic Vessels after Lymphadenectomy. PLoS One 7, e41126 (2012).

12. Mihara, M. et al. Indocyanine green lymphography is superior to lymphoscintigraphy in imaging diagnosis of secondary lymphedema of the lower limbs. J. Vasc. Surg. Venous Lymphat. Disord. 1, 194–201 (2013).

13. Narushima, M. et al. Indocyanine Green Lymphography Findings in Limb Lymphedema. J. Reconstr. Microsurg. 32, 072–079 (2015).

14. Yoon, J. A., Shin, M. J. & Kim, J. H. Indocyanine Green Lymphography and Lymphoscintigraphy Severity Stage Showed Strong Correlation in Lower Limb Lymphedema. Lymphat. Res. Biol. 19, 80–85 (2021).

15. Tan, I.-C. et al. Assessment of Lymphatic Contractile Function After Manual Lymphatic Drainage Using Near-Infrared Fluorescence Imaging. Arch. Phys. Med. Rehabil. 92, 756–764.e1 (2011).

16. Aldrich, M. B. et al. Concentration of indocyanine green does not significantly influence lymphatic function as assessed by near-infrared imaging. Lymphat. Res. Biol. 10, 20–4 (2012).

17. Rasmussen, J. C. et al. Human Lymphatic Architecture and Dynamic Transport Imaged Using Near-infrared Fluorescence. Transl. Oncol. 3, 362–372 (2010).

18. Cheon, H., et al. In Vivo Dynamic and Static Analysis of Lymphatic Dysfunction in Lymphedema Using Near-Infrared Fluorescence Indocyanine Green Lymphangiography. Arterioscler. Thromb. Vasc. Biol. 43, 2008–2022 (2023).

19. Gashev, A. A., Nagai, T. & Bridenbaugh, E. A. Indocyanine Green and Lymphatic Imaging: Current Problems. Lymphat. Res. Biol. 8, 127–130 (2010).

20. Weiler, M., Kassis, T. & Dixon, J. B. Sensitivity analysis of near-infrared functional lymphatic imaging. J. Biomed. Opt. 17, 066019 (2012).

21. Cheon, H., Kim, S. A., Kim, B. & Jeon, J. Y. Investigation of optimizing indocyanine green solution for in vivo lymphatic research using near-infrared fluorescence indocyanine green lymphangiography. Sci. Rep. 13, 14966 (2023).

22. Starosolski, Z. et al. Indocyanine green fluorescence in second near-infrared (NIR-II) window. PLoS One 12, e0187563 (2017).

23. Carr, J. A. et al. Shortwave infrared fluorescence imaging with the clinically approved near-infrared dye indocyanine green. Proc. Natl. Acad. Sci. 115, 4465–4470 (2018).

24. Cosco, E. D., Lim, I. & Sletten, E. M. Photophysical Properties of Indocyanine Green in the Shortwave Infrared Region. ChemPhotoChem 5, 727–734 (2021).

25. Hansen, C. et al. Dynamic multispectral NIR/SWIR for in vivo lymphovascular architectural and functional quantification. J. Biomed. Opt. 29, (2024).

26. Molinelli, E. J. et al. Perturbation biology: inferring signaling networks in cellular systems. PLoS Comput. Biol. 9, e1003290 (2013).

27. Ogino, M., Sekizawa, D., Kitazono, J. & Oizumi, M. Designing optimal perturbation inputs for system identification in neuroscience. Elife 15, 2428–30 (2026).

28. Schmitz, K. H. et al. Weight lifting in women with breast-cancer-related lymphedema. N. Engl. J. Med. 361, 664–73 (2009).

29. Cormie, P. et al. Is it safe and efficacious for women with lymphedema secondary to breast cancer to lift heavy weights during exercise: a randomised controlled trial. J. Cancer Surviv. 7, 413–424 (2013).

30. Hasenoehrl, T., Keilani, M., Palma, S. & Crevenna, R. Resistance exercise and breast cancer related lymphedema – a systematic review update. Disabil. Rehabil. 42, 26–35 (2020).

31. Son, W. C., Kim, S. A., Kim, A. H., Cheon, H. & Jeon, J. Y. Effects of Forearm Resistance Exercises on Breast Cancer-Related Lymphedema Using Segmental Bioelectrical Impedance Analysis: A Pilot Randomized Controlled Trial. J. Clin. Med. 13, 7200 (2024).

32. Groenlund, J. H., Telinius, N., Skov, S. N. & Hjortdal, V. A Validation Study of Near-Infrared Fluorescence Imaging of Lymphatic Vessels in Humans. Lymphat. Res. Biol. 15, 227–234 (2017).

33. Kim, S. A., Gelvosa, M. N., Cheon, H. & Jeon, J. Y. The effects of postoperative treadmill exercise on rats with secondary lymphedema. PLoS One 18, e0285384 (2023).

34. Suami, H., Yamashita, S., Soto-Miranda, M. A. & Chang, D. W. Lymphatic Territories (Lymphosomes) in a Canine: An Animal Model for Investigation of Postoperative Lymphatic Alterations. PLoS One 8, e69222 (2013).

35. Cheon, H., Gelvosa, M. N., Kim, S. A., Song, H. Y. & Jeon, J. Y. Lymphatic channel sheet of polydimethylsiloxane for preventing secondary lymphedema in the rat upper limb model. Bioeng. Transl. Med. 8, 1–12 (2023).

36. Schindelin, J. et al. Fiji: an open-source platform for biological-image analysis. Nat. Methods 9, 676–682 (2012).

37. Chong, C. et al. In vivo visualization and quantification of collecting lymphatic vessel contractility using near-infrared imaging. Sci. Rep. 6, 22930 (2016).

38. Seki, Y. et al. Real-time Indocyanine Green Videolymphography Navigation for Lymphaticovenular Anastomosis. Plast. Reconstr. Surg. - Glob. Open 7, e2253 (2019).

39. Hara, H., Hirai, M., Mihara, M., Hirayama, T. & Terao, Y. Time lag between functional and structural lymphatic changes after lymphadenectomy: Insights from ICG lymphography and lymphatic ultrasound. PLoS One 21, e0345408 (2026).

40. Pearson, R. K. Outliers in process modeling and identification. IEEE Trans. Control Syst. Technol. 10, 55–63 (2002).

41. Lambert, P. & Eilers, P. H. C. Bayesian proportional hazards model with time-varying regression coefficients: a penalized Poisson regression approach. Stat. Med. 24, 3977–89 (2005).

42. Varma, S. & Simon, R. Bias in error estimation when using cross-validation for model selection. BMC Bioinformatics 7, 91 (2006).

43. Cheon, H. et al. Lymphatic-specific magnetic resonance lymphangiography biomarkers for grading lymphedema in animal models. Sci. Rep. 16, 10008 (2026).

44. Scallan, J. P. et al. Independent and interactive effects of preload and afterload on the pump function of the isolated lymphangion. Am. J. Physiol. Circ. Physiol. 303, H809–H824 (2012).

45. Gousopoulos, E., Proulx, S. T., Scholl, J., Uecker, M. & Detmar, M. Prominent Lymphatic Vessel Hyperplasia with Progressive Dysfunction and Distinct Immune Cell Infiltration in Lymphedema. Am. J. Pathol. 186, 2193–2203 (2016).

46. Avraham, T. et al. Th2 differentiation is necessary for soft tissue fibrosis and lymphatic dysfunction resulting from lymphedema. FASEB J. 27, 1114–1126 (2013).

47. Kornuta, J. A. et al. Effects of dynamic shear and transmural pressure on wall shear stress sensitivity in collecting lymphatic vessels. Am. J. Physiol. Regul. Integr. Comp. Physiol. 309, R1122–34 (2015).

48. Zampell, J. C. et al. CD4+ Cells Regulate Fibrosis and Lymphangiogenesis in Response to Lymphatic Fluid Stasis. PLoS One 7, e49940 (2012).

49. Varoquaux, G. Cross-validation failure: Small sample sizes lead to large error bars. Neuroimage 180, 68–77 (2018).

50. Solari, E., Marcozzi, C., Negrini, D. & Moriondo, A. Lymphatic Vessels and Their Surroundings: How Local Physical Factors Affect Lymph Flow. Biology (Basel). 9, (2020).

51. Sukhbaatar, A. et al. Lymphatic topology reveals a novel intranodal lympho-venous shunt. J. Pathol. 268, 477–492 (2026).

