## Supplementary material for "Multidimensional Modeling of Lymphatic Waveforms Links Transport Dysfunction to Tissue Remodeling in Lymphedema": Fig. S1, Fig. S2, Fig. S3, Fig. S4, Fig. S5, Fig. S6. Tab. S1, Tab. S2, Tab. S3, Tab. S4, Tab. S5

### Supplementary Information

#### Recovery of Collecting Lymphatic Pump Organization Is Associated with Reduced Tissue Remodeling in Experimental Lymphedema

#### Supplementary Methods

##### Surgical procedure

Animal procedures were performed under a controlled surgical environment using a surgical microscope system (F170; Carl Zeiss, Jena, Germany), microsurgical instruments, and a portable electrocautery unit (Bovie®; Symmetry Surgical Inc., Antioch, TN). The same investigator performed all surgical procedures according to a standardized protocol. Before surgery, rats were anesthetized with 4% isoflurane gas (Ifran Solution; Hana Pharm Co. Ltd., Hwaseong, Republic of Korea) delivered in a gas mixture of 70% nitrous oxide and 30% oxygen. General anesthesia was then maintained using a combination of tiletamine/zolazepam (CAS No. 14176-50-2; 50 mg/kg; Zoletil®; Virbac, Carros, France) and xylazine (CAS No. 7361-61-7; Rompun®; Bayer Korea, Seoul, Republic of Korea) at a 5:1 ratio. The surgical field, including the upper limb and proximal axillary region, was exposed by blunt dissection after making a circumferential skin incision along the boundary between the neck and axillary area. In the ventral position, the axillary lymph nodes (ALNs) were identified between the lateral border of the pectoralis major muscle and the dorsal aspect of the latissimus dorsi muscle, where they were surrounded by nerve fibers, blood vessels, and adipose tissue. The brachial lymph nodes (BLNs) and surrounding adipose tissue were located in the anatomical space between the triceps brachii and latissimus dorsi muscles. The ALNs, BLNs, and adjacent adipose tissues were carefully dissected under microscopic visualization, with particular attention to preserving nearby blood vessels and nerves. After lymph node dissection, the cut edges of the skin were cauterized using the electrocautery unit. Both skin edges were then sutured to the underlying muscles using 6–0 nylon sutures, leaving an approximately 1—2 mm skin gap. This gap healed as a scar within one week after surgery, thereby forming a physical barrier that inhibited lymphatic reconnection between the distal and proximal intradermal LVs (Suppl. Fig. S1). To prevent postoperative bacterial infection, gentamicin (CAS No. 1405-41-0; 0.08 mg/kg; Gentamicin Inj.; Shin Poong Pharm., Seoul, Republic of Korea) was administered after surgery. Ketoprofen (CAS No. 22071-15-4; 1 mg/kg; SCD Ketoprofen Inj.; SamChunDang Pharm., Seoul, Republic of Korea) was administered intramuscularly to reduce postoperative pain. Two days after surgery, the dissected limb was locally irradiated to promote tissue fibrosis and establish secondary lymphedema. Before irradiation, animals were anesthetized and positioned in a biological irradiator designed for small-animal experiments (X-Rad 320; Precision X-Ray, Madison, CT). The surgical region was exposed to a total radiation dose of 20 Gy at a dose rate of 1 Gy/min, while the remaining body was shielded with an 8 mm lead plate providing 99.9% radiation protection. The animals were housed in an environment with a 12-hour light/dark cycle, stable filtered air, and controlled humidity conditions. They had continuous access to water and food ad libitum, except on the day preceding the experiment. To ensure accurate measurements, fur on the animals' upper limbs was consistently removed using electric clippers and depilatory cream throughout the study. Following the experiments, the animals were euthanized via carbon dioxide inhalation for 7 minutes, in compliance with American Veterinary Medical Association (AVMA) guidelines.

##### The experimental endpoints

The primary endpoint was the recovery of unilateral upper limb lymphedema following the exercise intervention, as assessed by longitudinal imaging and histological analysis. Secondary endpoints included animal survival, completion of the scheduled follow-up period, and recovery without complications requiring IACUC intervention. Animals were excluded if they were unable to complete the exercise intervention protocol or met predefined humane endpoints, including marked body-weight loss, persistent pain or distress, wound dehiscence, infection, or other wound-related complications. In such cases, animals were withdrawn from the study and euthanized humanely in accordance with IACUC-approved guidelines. Imaging-related endpoints included successful visualization of LVs and drainage patterns using the NIR-I imaging system, as well as acquisition of analyzable lymphatic contractile signals using the SWIR imaging system. These imaging and signal-analysis endpoints were used to quantify lymphatic drainage and lymphangio-dynamics across experimental groups.

#### Longitudinal assessment of upper-limb swelling

Upper limb (forearm region) volume was measured during the follow-up period to validate the successful establishment and maintenance of the lymphedema animal model. Although limb swelling does not directly quantify lymphatic flow, it reflects lymphatic drainage impairment by representing lymph fluid retention and tissue deformation. Bilateral upper limb volumes were measured using photographic analysis. After anesthesia, animals were placed in a standardized dorsal position. Consistent with clinical limb-volume assessment, the upper limb segment between the wrist and elbow was approximated as a conical frustum. The wrist diameter, elbow-level diameter, and distance between the wrist and elbow were measured using ImageJ software. Upper limb volume was calculated using the following conical frustum formula as,

$$V = \frac{\pi h}{12}({D_1}^2 + D_1 D_2 + {D_2}^2)$$

where $V$ is the estimated upper-limb volume, $h$ is the distance between the wrist and elbow, $D_1$ is the wrist diameter, and $D_2$ is the elbow-level diameter [1,2].

#### Forelimb grip strength test

Forelimb grip strength was assessed as a functional outcome of upper-limb performance using a rodent grip strength meter (JD-A-22; Jeungdo Bio & Plant Co., LTD., Seoul, Republic of Korea), according to established forelimb grip strength testing protocols. Briefly, rats were acclimated to the testing room for at least 30 minutes before measurement. Each rat was gently held by the base of the tail and allowed to grasp the metal grid with its forepaws while the body was maintained in a horizontal position. The animal was then pulled backward steadily along the axis of the force sensor until it released its grip, and the maximal force generated before release was recorded. To minimize variability, all measurements were performed at the same time of day by an investigator blinded to group allocation. The mean of the valid three trials was used as the representative grip strength value for each animal.

#### Tracer administration for imaging of intestitial and lymphatic fluid

To assess interstitial clearance and lymphatic drainage, ICG and Evans blue dye solution (CAS No. 314-13-6; 2.5 mg/mL; Sigma-Aldrich, Saint Louis, MO) were employed. ICG dye powder (CAS No. 3599-32-4; Diagno Green inj.; Daiichi Sankyo, Tokyo, Japan) was dissolved in bovine serum albumin (BSA) aqueous solution (CAS No. 9048-46-8; Sigma-Aldrich, Saint Louis, MO) to prepare an ICG–BSA complex solution containing 20 µg/mL ICG and 25 mg/mL BSA solution [3]. The use of BSA was intended to stabilize the ICG molecules and enhance the signal-to-background ratio of the NIRF-ICGL signal by reducing nonspecific diffusion and improving fluorescence retention within lymphatic drainage pathways. A 20 µL volume of dye solution was administered into the interdigital region between the third and fourth toes of the paw using a 36-gauge syringe. The injection was performed intradermally or subcutaneously in both the normal and lymphedema-affected limbs, depending on the purpose of each assay. Evans blue dye was injected immediately after lymph node dissection to evaluate distal interstitial clearance, whereas ICG was administered during NIRF-ICGL imaging for qualitative assessment of lymphatic drainage and dynamic analysis of lymphatic flow.

#### NIR-I fluorescence imaging system and static lymphatic drainage assessment

Static NIRF-ICGL was performed using a custom-built NIR-I imaging system with a relatively wide field of view, which was suitable for visualizing global lymphatic drainage patterns in the upper limb. The system was adapted from a commercial digital camera (Canon EOS 5D; Canon, Tokyo, Japan) equipped with a bandpass filter (FF01-832/27-50-D; Semrock, West Henrietta, NY) to isolate the NIR fluorescence emission spectrum between 810 and 850 nm. ICG fluorescence was excited using an LED light source with a peak wavelength of 730 nm and a total output power of 4.2 W (LST1-01G01-FRD1-00; Opulent Americas, Raleigh, NC). The 730-nm LED light source was selected because its emission peak is spectrally separated from the detection window (bandpass filter window) and does not substantially emit light within the detection range, thereby minimizing autofluorescence and excitation light leakage and enabling acquisition of high-contrast NIRF images. The optical spectrum of the imaging setup was measured using a commercial visible–IR spectrometer (USB-650 Red Tide Spectrometer; Ocean Insight, Orlando, FL). This CMOS-based camera system provided a broad imaging area and enabled high-resolution visualization of superficial lymphatic drainage patterns after ICG administration (Supple. Fig. S3). Before imaging, animals were anesthetized with a mixture of tiletamine/zolazepam and xylazine. Hair on the upper limbs was removed using an electric clipper followed by depilatory cream to minimize light scattering and improve image quality.

The NIR-I system was primarily used to acquire static NIRF-ICGL images for qualitative assessment of lymphatic drainage, dermal backflow, and contrast-agent retention in the normal and lymphedema-affected upper limbs. Static NIRF-ICGL was performed at 2-week intervals from Week 0 to Week 6, including Weeks 0, 2, 4, and 6, to evaluate global lymphatic drainage patterns, DB, ICG retention, and LV dilation in the normal (NORM) and lymphedema-affected upper limbs (CTRL, HIE, and LIE). Static NIRF-ICGL images were acquired from the dorsal upper-limb region extending from the wrist to the shoulder, including the BLN area. DB patterns were classified according to the grading system used in our previous study [2,4]. Images were graded from grade 0 to grade 5, with grade 0 representing a normal linear lymphatic drainage pattern without DB and higher grades representing progressively abnormal DB-like fluorescence patterns. Each image was assigned a DB score corresponding to its grade. For example, grade 1 was assigned a score of 1. DB scores for lymphedema animals were recorded separately for each animal at each time point and summarized using per-animal distributions. Because DB grade is an ordinal repeated measure, longitudinal group differences were evaluated using an ordinal mixed-effects model or an equivalent repeated-measures ordinal analysis. The NORM group was used as the reference condition and was excluded from the summation of lymphedema severity scores. This method provided a semi-quantitative index of lymphedema severity based on static NIRF-ICGL patterns.

#### SWIR imaging system

The SWIR imaging system was configured using an InGaAs-sensor camera (NIT WiDy SenS 640V-ST; New Imaging Technologies, Verrières-le-Buisson, France) equipped with an 853-nm long-pass filter (BLP01-830R-25; Semrock, West Henrietta, NY). To isolate contractile signals from individual lymphangions, a ×5 magnification setup with a focal length of 200 mm was used (378-802-12; Mitutoyo Corporation, Kawasaki, Japan). The experimental workflow involved first identifying lymphatic drainage pathways over a wide field of view using the NIR-I imaging system, followed by precise SWIR imaging of selected collecting LVs. ICG fluorescence was excited using a 785 nm continuous-wave laser (FC-785; Changchun New Industries Optoelectronics Tech. Co., Ltd., Changchun, China), delivering an irradiance of 15.3 $J/cm^2$ per minute. In contrast to the static NIR-I imaging protocol, the ICG mixture was administered using a syringe pump (KDS100; kd scientific, Holliston, MA) at a constant infusion rate of 5 µL/min to maintain stable fluorescence signal intensity during dynamic recording.

#### The fast Fourier transform and continuous wavelet transform

The time-domain fluorescence intensity signals were transformed into the frequency domain to identify the dominant frequency components of lymphatic contractions using the fast Fourier transform (FFT) as,

$$X(f) = \int_{-\infty}^{\infty} x(t)\, e^{-i2\pi ft} dt$$

where $X(f)$ is the transformed frequency-domain signal, $x(t)$ is the original time-domain signal, $i$ is the imaginary unit, and $f$ is the ordinary frequency ($f = \frac{\omega}{2\pi}$, $\omega$ is circular frequency). Spectral parameters were calculated within the predefined total analysis range, $B_{\text{total}} = 0.01 - 1.00\ \text{Hz}$. Continuous wavelet transform (CWT) was subsequently applied to evaluate time-dependent changes in lymphatic contraction frequency. The Morlet wavelet was used as the mother wavelet ($\psi$), and the CWT was defined as follows.

$$W(a, b) = \frac{1}{\sqrt{a}} \int_{-\infty}^{\infty} x(t)\, \psi^* \left( \frac{t - b}{a} \right) dt$$

In this equation, $W(a, b)$ represents the correlation coefficient, $\psi^*$ denotes the complex conjugate of the wavelet, while $a$ and $b$ are the scale and shift parameters, respectively. The scale parameter $a$ was converted into the pseudo-frequency $f_P$ as follows:

$$f_P = \frac{f_c}{a \cdot \Delta t}$$

where $f_c$ is the center frequency of the wavelet and $\Delta t$ is the sampling period.

Data handling and numerical computation were performed using pandas and NumPy. Baseline correction, smoothing, decimation, and statistical analyses were performed using SciPy (version 1.17.0). FFT analysis was performed using NumPy (version 2.3.5), and CWT analysis was performed using PyWavelets (version 1.9.0) with a complex Morlet wavelet. The default wavelet was cmor1.5-1.0, and the target frequency range was 0.01–1.0 Hz. Frequencies were sampled on a logarithmic scale. Before CWT analysis, the signal was decimated with a zero-phase finite-impulse-response filter to reduce computational load while preserving the low-frequency lymphatic contraction components. Wavelet power was calculated as the squared magnitude of the CWT coefficients, and the global wavelet spectrum was obtained by averaging wavelet power across time. CWT analysis was used primarily to visualize and interpret the temporal persistence or intermittency of contractile-frequency activity.

#### Histological analysis

After completion of all longitudinal imaging and functional assessments, upper-limb tissue samples were harvested from the same anatomical regions used for imaging analysis. The collected tissues were fixed in 4% formaldehyde and rinsed with tap water for approximately 2 hours to remove residual fixative. The fixed tissues were then dehydrated through a graded ethanol series and cleared in xylene using an automated tissue processor (Excelsior ES; Thermo Fisher Scientific, Waltham, MA). The processed tissues were embedded in paraffin blocks using a paraffin embedding station (EG1150H; Leica, Wetzlar, Germany). Paraffin-embedded tissue blocks were sectioned into 5-µm-thick slices using a rotary microtome (RM2255; Leica, Wetzlar, Germany). For general histological evaluation, sections were stained with hematoxylin and eosin (H&E). H&E-stained sections were used to assess tissue-level changes associated with lymphedema and exercise-induced recovery, including dermal thickness, subcutaneous (SC) tissue structure, and fat deposition. Additionally, Masson's trichrome (MT) staining was performed according to the manufacturer's protocol of a trichrome stain kit (Abcam, Cambridge, UK) to evaluate fibrotic remodeling secondary to chronic inflammation.

For IHC analysis, LVs were evaluated using lymphatic endothelial markers. The primary antibodies used were rabbit polyclonal anti-Lymphatic vessel endothelial hyaluronan receptor-1 (LYVE-1) antibody (1:100; NB100-725; Novus Biologicals, Centennial, CO) and mouse/rat monoclonal anti-D2-

40 (Podoplanin) antibody (1:100; ACR266B; Biocare Medical, Pacheco, CA). LYVE-1 and D2-40 staining was performed to examine the structural status of LVs in the region of interest corresponding to the SWIR-based lymphangio-dynamic analysis. All histological and immunohistochemical slides were imaged using a light microscope (BX40; Olympus, Tokyo, Japan), and the images were analyzed using Fiji software.

#### Histological quantification

Subcutaneous (SC) thickness was quantified using H&E-stained upper-limb cross-sections. For each animal in each experimental group, six regions were randomly selected from the upper-limb section. The thickness of the tissue layer above the fascia was measured in each selected region using Fiji software. The mean value of the six measurements was calculated and used as the representative SC thickness for each animal.

Fat cell size was quantified as the equivalent diameter of adipocytes in the SC adipose tissue layer on H&E-stained sections. For each animal, six regions were randomly selected within the SC fat tissue layer. Because most adipocytes showed an approximately circular morphology, individual fat cells within the selected regions were measured by fitting or delineating the closest circular boundary corresponding to each cell profile. The diameter of each approximated circular cell profile was measured using Fiji software. The mean equivalent diameter of fat cells was calculated for each animal and used for group-level analysis.

LV area was quantified using Fiji software. For each slide, three anatomically matched regions were selected from the lateral aspect of the upper arm, where collecting LVs are expected to be present. LVs were identified based on overlapping LYVE-1 and D2-40 immunostaining. Because most LVs had irregular and free-form morphology, the vessel area was manually delineated along the stained lymphatic endothelial boundary using the freehand selection tool in Fiji software. The enclosed area was then measured, and the mean LV area from the six regions was calculated for each sample.

Collagen deposition was also quantified in MT-stained sections using Fiji software. To measure the total tissue area, the original RGB images were duplicated, converted to 8-bit grayscale, and thresholded to separate the tissue section from the background. The dermal ROI area was then measured from the thresholded tissue mask in the six regions for each sample. To isolate collagen-positive regions, the original color images were processed using the Color Deconvolution plugin with the built-in “Masson Trichrome” vector, which separates the blue collagen signal from the red cytoplasmic/muscle signal and the nuclear signal [5]. A fixed threshold was applied to the isolated collagen channel across all samples to define collagen-positive areas. The collagen-positive area was measured, and the MT staining area ratio was calculated as the collagen-positive area divided by the total tissue area. The final value was expressed as a decimal point value (Supple. Fig. S4).

#### The calculation method for extract 8 features from waveforms

To analyze the lymphatic contraction behavior detailly, we categorized four parameters, which are amplitude-related activity, rhythm organization, contraction frequency, and spectral contractile behavior, based on our mathematical model. We then quantified each feature according to the formulas presented below.

Oscillation burden ($OB$) for discretely sampled data in this study was defined as the absolute area under the baseline-corrected waveform normalized by recording duration.

$$OB = \frac{\Delta t}{T} \sum_{i=0}^{N-1} | x_i |$$

where $x_i = x(t_i)$, $N$ is the number of acquired samples $\Delta t = 1/f_s$ is the sampling interval, and $T$ is the total recording duration. Under the measured signal, oscillation burden can also be approximated following as,

$$OB \approx \frac{A_S}{T} \sum_{n=1}^{N_p} | a_n |$$

where $A_S = \int_{-\infty}^{\infty} | S(\tau) | \, d\tau$ is the absolute area of the normalized event waveform.

Thus, oscillation burden reflects the cumulative magnitude of contraction-associated fluorescence activity during the recording period.

Pump strength ($PS$) was defined as the positive peak amplitude of the detected contraction-associated events because contraction-associated peaks were defined in the positive direction after baseline correction.

$$PS = \frac{1}{N_p} \sum_{n=1}^{N_p} a_n$$

Pump strength represents the average temporal prominence of individual pulsatile lymphatic events. It does not represent absolute ICG fluorescence intensity or direct mechanical contraction force. To reduce sensitivity to extreme event amplitudes, the mean amplitude of peak was used as a robustness measure in this study.

$$PS_{\text{mean}} = \text{mean}\left(a_1, a_2, \ldots, a_{N_p}\right)$$

Peak rate ($PR$) was calculated as the number of detected events per unit recording time $(t_1, t_2, \ldots, t_{N_p})$ of a minute.

$$PR = \frac{60N_p}{T}$$

Peak rate represents the temporal occurrence rate of detectable pulsatile lymphatic events. All waveforms were analyzed using the same predefined peak-detection criteria, including minimum peak prominence, minimum peak distance, and minimum peak width.

Rhythm irregularity ($RI$) was defined as the coefficient of variation of the interpeak intervals, which was calculated as the standard deviation of the intervals between consecutive detected peaks divided by their mean.

$$RI = \frac{SD_{|P|}}{|\bar{P}|}$$

where $|\bar{P}|$ is the interval between two consecutive contraction-associated events (interpeak interval) and $SD_{|P|}$ is the standard deviation of the interpeak intervals. The mean interpeak interval was calculated as $|\bar{P}| = \frac{1}{M} \sum_{n=1}^{N_p-1} |P|_n$ $(M = N_p - 1)$ and the sample standard deviation of the interpeak intervals within an individual waveform was calculated as $SD_{|P|} = \sqrt{\frac{1}{M-1} \sum_{n=1}^{M} (|P|_n - |\bar{P}|)^2}$. It represents beat-to-beat variability in contraction timing. A low rhythm-irregularity value indicates regularly timed contraction-associated events, whereas a high value indicates greater beat-to-beat variability and unstable lymphatic rhythmicity.

Dominant frequency ($f_{\text{dom}}$) was defined as the frequency showing the maximum spectral power within the total analysis range.

$$f_{\text{dom}} = \arg max\, P(f_k) \text{ when, } f_k \in B_{\text{total}}$$

where $k$ denotes the frequency-bin index within 0.01─1.00 Hz, frequency corresponding to the $k$-th Fourier coefficient is $f_k = \frac{\omega_k}{2\pi} = \frac{k f_s}{N}$, and spectral power at frequency $f_k$ is $P(f_k) = | X(\omega_k) |^2$. Dominant frequency represents the most prominent repetitive frequency component of the lymphangio-dynamic waveform. Although peak rate and dominant frequency are related, they describe different properties. Peak rate is obtained directly from detected event times $t_n$, whereas dominant frequency is determined from the global frequency composition of the complete waveform and it can be observed as a significant peak in the frequency spectrum.

Stasis (ST) was defined as the relative contribution of low-frequency power.

$$ST = \frac{P_{\text{slow}}}{P_{\text{total}}} = \frac{\sum_{k:\, 0.01 \le f_k < 0.02} P(f_k)}{\sum_{k:\, 0.01 \le f_k \le 1.00} P(f_k)}$$

The low-frequency range associated with slow fluctuation was defined as $B_{\text{slow}} = 0.01 - 0.02$ Hz. A higher value indicates a greater contribution of slowly varying activity, which may reflect sluggish lymphatic transport, prolonged fluorescence retention, or stasis-related signal behavior. Importantly, this parameter was calculated from the residual dynamic signal after removal of $\hat{B}(t)$. It therefore represents biological low-frequency fluctuation within the analysis range rather than the acquisition-related baseline itself.

The relative contractile-band power ($CB$) was calculated as,

$$CB = \frac{P_{\text{contractile}}}{P_{\text{total}}} = \frac{\sum_{k:\, 0.02 \le f_k \le 0.80} P(f_k)}{\sum_{k:\, 0.01 \le f_k \le 1.00} P(f_k)}$$

The predefined lymphatic contractile-frequency range was $B_{\text{contractile}} = 0.02 - 0.80$ Hz. A higher contractile-band value indicates that a larger proportion of total spectral activity is concentrated within the predefined lymphatic contraction-frequency range.

Rhythm disorder ($RD$) was quantified using normalized spectral entropy [6,7], so that spectral power within the total analysis range should be converted to a normalized distribution $q_k = \frac{P(f_k)}{P_{\text{total}}} = \frac{P(f_k)}{\sum_{j=1}^{K} P(f_j)}$.

According to Shannon’s entropy formula [8] $H = -\sum_{m=1}^{M} p(m) \ln P(m)$, the spectral entropy was normalized by its maximum possible value.

$$RD = -\frac{\sum_{k=1}^{K} q_k \ln q_k}{\ln K} = \frac{H}{\ln K}$$

A value approaching 0 indicates that spectral power is concentrated within a limited number of frequencies, consistent with an organized rhythm. A value approaching 1 indicates broadly distributed spectral power and a disorganized waveform.

#### Standardization of lymphangio-dynamic waveform features for PCA

Eight quantitative features extracted from the NIRF-ICG intensity time-series were used as PCA inputs. Biological outcome variables, including clearance ratio, grip strength, dermal thickness, upper-limb volume (swelling), LV width, and LV area, were not included as PCA input variables and were used only for subsequent correlation and validation analyses. Before PCA, all waveform-derived features were standardized using z-scores to place variables with different physical units and numerical ranges on a common scale [9]. For each feature ($x$), the standardized value was calculated as,

$$z = \frac{x - \mu}{\sigma}$$

where $\mu$ and $\sigma$ represent the mean and standard deviation of the corresponding feature, respectively. Group labels were overlaid after PCA for interpretation, but they were not used during PCA fitting. The amplitude domain was calculated as the mean of standardized oscillation burden and pump strength. The rhythm organization domain was calculated as the inverse mean of standardized rhythm irregularity and rhythm disorder, so that higher values indicated more organized lymphatic rhythmicity. The frequency domain was calculated as the mean of the standardized peak rate and the dominant frequency. The spectral contractile domain was calculated by combining lower stasis and higher contractile band activity, so that higher values reflected a more contractile spectral profile.

#### Cross-validated regression models

To evaluate whether lymphangio-dynamic waveform features could predict independent biological and anatomical outcomes of lymphedema, we performed a supervised ML analysis using LOAOCV in Python (version 3.12.13) with scikit-learn (version 1.8.0) for regression, cross-validation, and model performance evaluation. Raw FFT and CWT data were not used for ML analysis. Instead, time-domain and frequency-domain information was summarized into scalar waveform-derived parameters, which were subsequently integrated into domain-level scores and LRI for regression analysis. The analysis was designed as an exploratory proof-of-concept approach rather than as a fully optimized predictive model, given the modest sample size. The input variables were derived from the same 8 waveform features used for PCA. These features were organized into several model input sets, which were a single three-domain lymphangio-dynamic recovery index (LRI), 3-domain scores, and the full set of eight standardized waveform features. The 3-domain input consisted of amplitude, rhythm, and spectral contractile components and was used as multivariate inputs for regression models. The LRI was calculated as the mean of these 3-domain scores.

The supervised regression analysis was performed to predict six independent outcome variables: clearance ratio, grip strength, dermal thickness, upper-limb volume, LV area, and MT staining area ratio. LV width was excluded from this analysis, because it implies dilatation of vessels similar to LV area. For each outcome, several regression models were tested, which are linear regression using LRI as a single predictor, Ridge regression using 3-domain scores, and Ridge or ElasticNet regression using the full 8-feature waveform matrix [10–12]. Additional ElasticNet models were also applied to LRI, and 3-domain input sets to evaluate whether combined L1/L2 regularization improved estimation compared with simpler linear or Ridge models. All model evaluation was performed using LOAOCV. Specifically, z-score normalization parameters were estimated from the training animals only and then applied to the held-out animal. Domain scores and LRI values were recalculated within each training fold using the fold-specific standardized features. This procedure was used to prevent information leakage from the test animal into feature scaling or composite index construction.

For these regression models, the relationship between lymphangio-dynamic features and each biological outcome was modeled as:

$$y = f(X) + \epsilon$$

where $y$ represents the target biological outcome, $X$ represents the selected lymphangio-dynamic input feature set, and $\epsilon$ represents the residual error. Linear regression was used for the single-index LRI model. Ridge regression minimized the squared estimation error with an L2 penalty.

$$\hat{\beta} = \text{Minimize} \left\{ \sum_{i=1}^{n} (y_i - X_i \beta)^2 + \alpha \sum_{j=1}^{p} {\beta_j}^2 \right\}$$

ElasticNet regression minimized the squared estimation error with combined L1 and L2 regularization.

$$\hat{\beta} = \text{Minimize} \left\{ \frac{1}{2n} \sum_{i=1}^{n} (y_i - X_i\beta)^2 + \alpha \left[ \rho \sum_{j=1}^{p} |\beta_j| + \frac{1-\rho}{2} \sum_{j=1}^{p} {\beta_j}^2 \right] \right\}$$

where $\alpha$ is the regularization strength and $\rho$ is the L1 mixing ratio. $\alpha = 1.0$ was fixed before model evaluation. This regularization was used to reduce coefficient instability arising from correlations among the three physiological domain scores. Ridge regression was fitted using only the training animals, and the outcome of the held-out animal was then estimated. This procedure was repeated until every animal had served once as the held-out observation. Experimental group labels and held-out outcome values were not used as inputs to the Ridge model.

Cross-validated regression performance was summarized using the coefficient of determination $R^2$, root mean squared error (RMSE), mean absolute error (MAE), Pearson correlation coefficient $r$, and Spearman rank correlation coefficient $\rho$ between observed and predicted values. Model coefficients were calculated from the full dataset only for descriptive interpretation, whereas all reported estimation metrics were based on cross-validated held-out estimations. Normalized RMSE (NRMSE) was calculated relative to the observed range of each outcome.

$$\text{NRMSE} = \frac{\text{RMSE}}{\max(y) - \min(y)}.$$

All reported regression metrics were calculated from the pooled held-out estimates obtained across the 30 LOAOCV folds. Full-cohort model coefficients were used only for descriptive visualization and were not used to calculate cross-validated performance. Two LOAOCV baseline estimators were also evaluated for comparison. For the intercept-only baseline, the held-out animal was assigned the mean outcome value of all remaining training animals. For the known-group-mean baseline, the held-out animal was assigned the mean outcome value of the remaining training animals belonging to the same experimentally assigned group. The known-group-mean baseline therefore used known experimental group membership and was included as a benchmark for determining how much predictive structure could be attributed to between-group differences; it was not considered a waveform-based or independently deployable prediction model.

To interpret the contribution of each lymphangio-dynamic domain to model estimation, Shapley Additive exPlanations (SHAP) values were calculated for the fold-wise Ridge regression models [13]. The SHAP value for each domain was computed as the product of the learned model coefficient and the deviation of the domain score from its expected value in the training set. SHAP values were calculated within each LOAOCV fold to avoid animal-level data leakage. SHAP analysis was performed using Python software (version 3.12.13) with the SHAP package (version 0.50.0) to estimate domain-level feature contributions to model prediction.

#### Statistical and correlation analysis

All quantitative data are expressed as the mean ± standard deviation (SD) unless otherwise specified. Computations were performed using GraphPad Prism 11 and SPSS version 19.0 (IBM, Chicago, IL). Normality of continuous variables was assessed using the Shapiro–Wilk test. For comparisons to two groups, a two-sided Student’s t-test was used. For comparisons among multiple experimental groups, one-way analysis of variance (ANOVA) was used for normally distributed variables, followed by Tukey’s post hoc test for pairwise comparisons. For variables that did not satisfy the normality assumption, the Kruskal–Wallis test was used, followed by Dunn’s post hoc test with multiple-comparison correction.

For longitudinal measurements, including upper-limb volume measured across multiple time points, a linear mixed-effects model was used. Group, time, and group-by-time interaction were included as fixed effects, and individual animals were included as random effects to account for repeated measurements within the same animal. When a significant group-by-time interaction was observed, post hoc comparisons were performed at individual time points with correction for multiple comparisons.

For PCA, all waveform-derived features were standardized before dimensionality reduction. Group labels were not used during PCA fitting and were overlaid only for visualization. For supervised ML analyses, all reported regression and classification metrics were calculated using LOAOCV. In each cross-validation fold, preprocessing steps, including z-score normalization and calculation of domain scores or LRI values, were performed using the training animals only and then applied to the held-out animal. All statistical tests were two-sided. Statistical significance was defined as $*p < 0.05$. When multiple comparisons were performed, adjusted p-values were reported. Exploratory analyses, including PCA-LDA, regression modeling, and classification modeling, were interpreted in the context of the sample size and cross-validation design.

Pairwise correlation coefficients were calculated between waveform-derived features or domain-level scores and biological outcome variables. Pearson correlation analysis was used to assess linear associations between continuous variables. Spearman's rank correlation analysis was additionally performed as a non-parametric sensitivity analysis because of the small sample size and potential non-normal distribution of several variables. Statistical significance was assessed using two-sided tests, and correction for multiple comparisons was performed using the Benjamini–Hochberg false discovery rate procedure when multiple pairwise correlations were evaluated simultaneously.

### Supplementary Figures and Tables

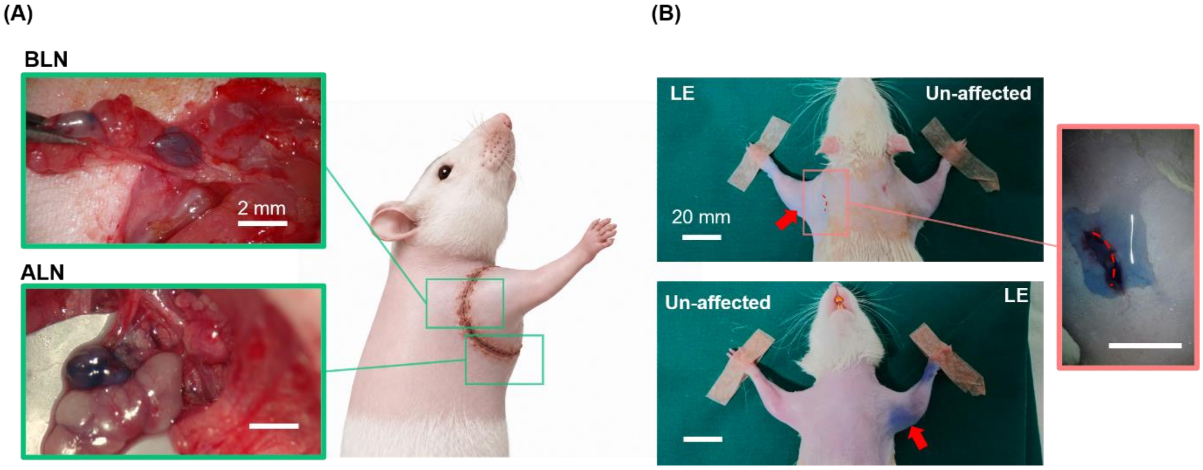


**Supplementary Figure S1.** (A) Representative intraoperative photographs show Evans blue-labeled axillary (upper left) and brachial (lower left) lymph nodes before surgical excision. (B) Representative whole-animal photographs obtained after intradermal Evans blue injection into both forepaws demonstrate asymmetric dye retention (red arrow) and lymphatic stasis in the lymphedematous (LE) limb compared with the contralateral unaffected limb. The boxed region is enlarged at right to show localized dye and interstitial fluid accumulation adjacent to the surgical site (red dashed line). Scale bars, 2 mm (intraoperative images) and 20 mm (whole-animal images).

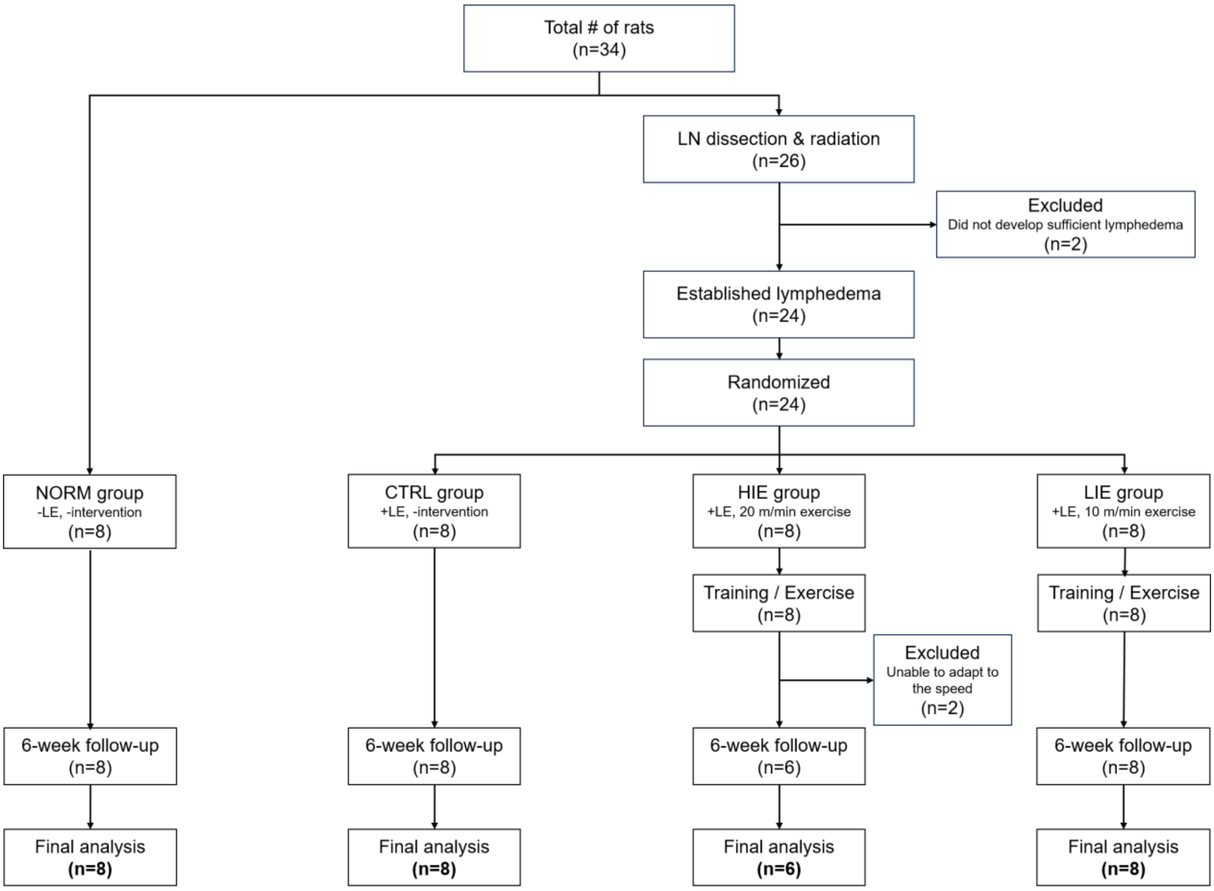


**Supplementary Figure S2.** Animal enrollment, allocation, exclusion, and analysis flow in this study.

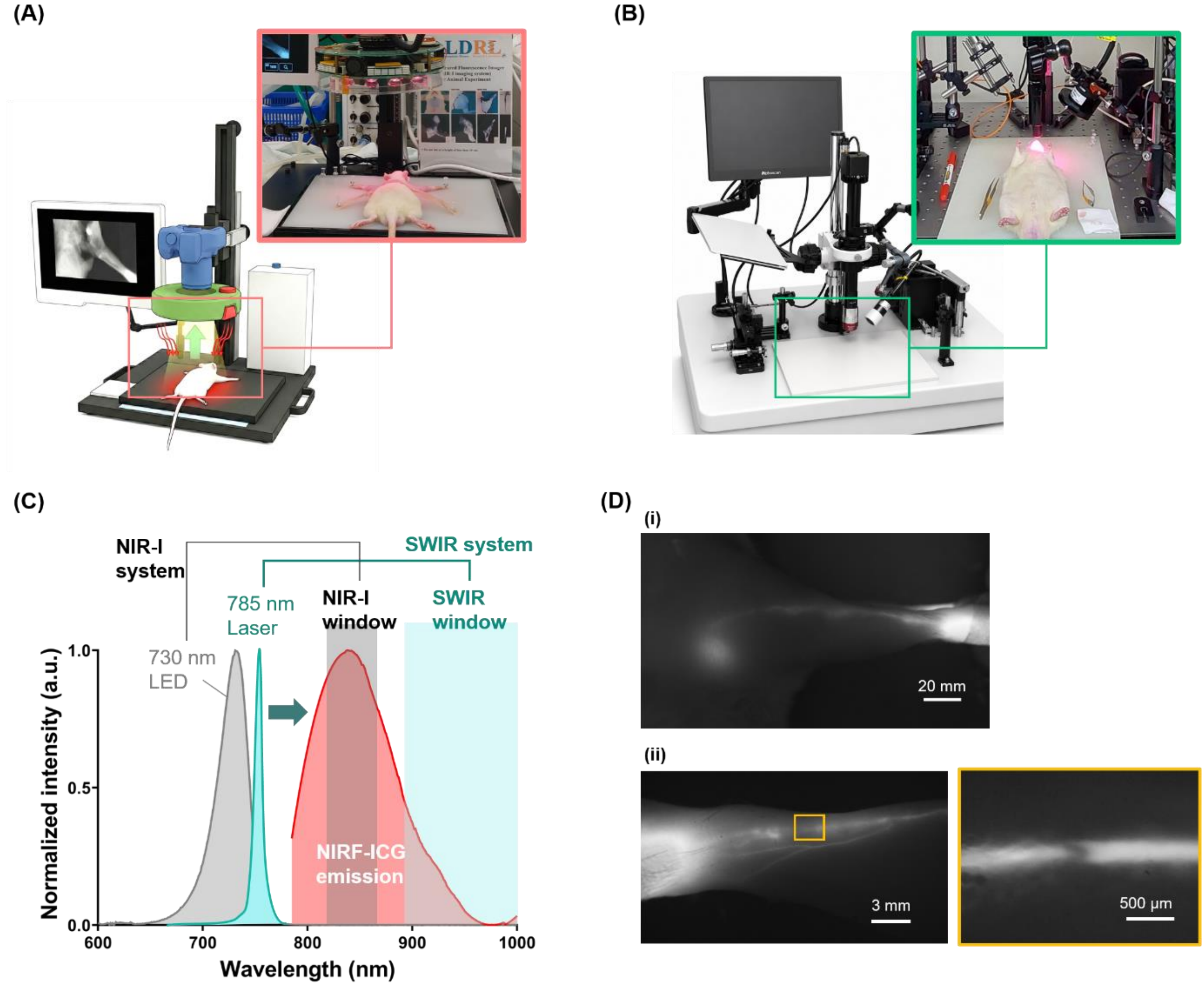



**Supplementary Figure S3.** Optical imaging systems used for static and dynamic assessment of upper-limb lymphatic function. (A) Schematic representation and photograph of the whole-animal near-infrared fluorescence indocyanine green lymphangiography (NIRF-ICGL) system. (B) Schematic representation and photograph of the custom microscope-based short-wave infrared (SWIR) lymphangio-dynamic imaging system. (C) Excitation and emission spectra of both systems. (D) (i) Representative image of upper limb in NIR-I system and (ii) SWIR system image for lymphatic vessels in upper limb (yellow box: 16x upscaled image).

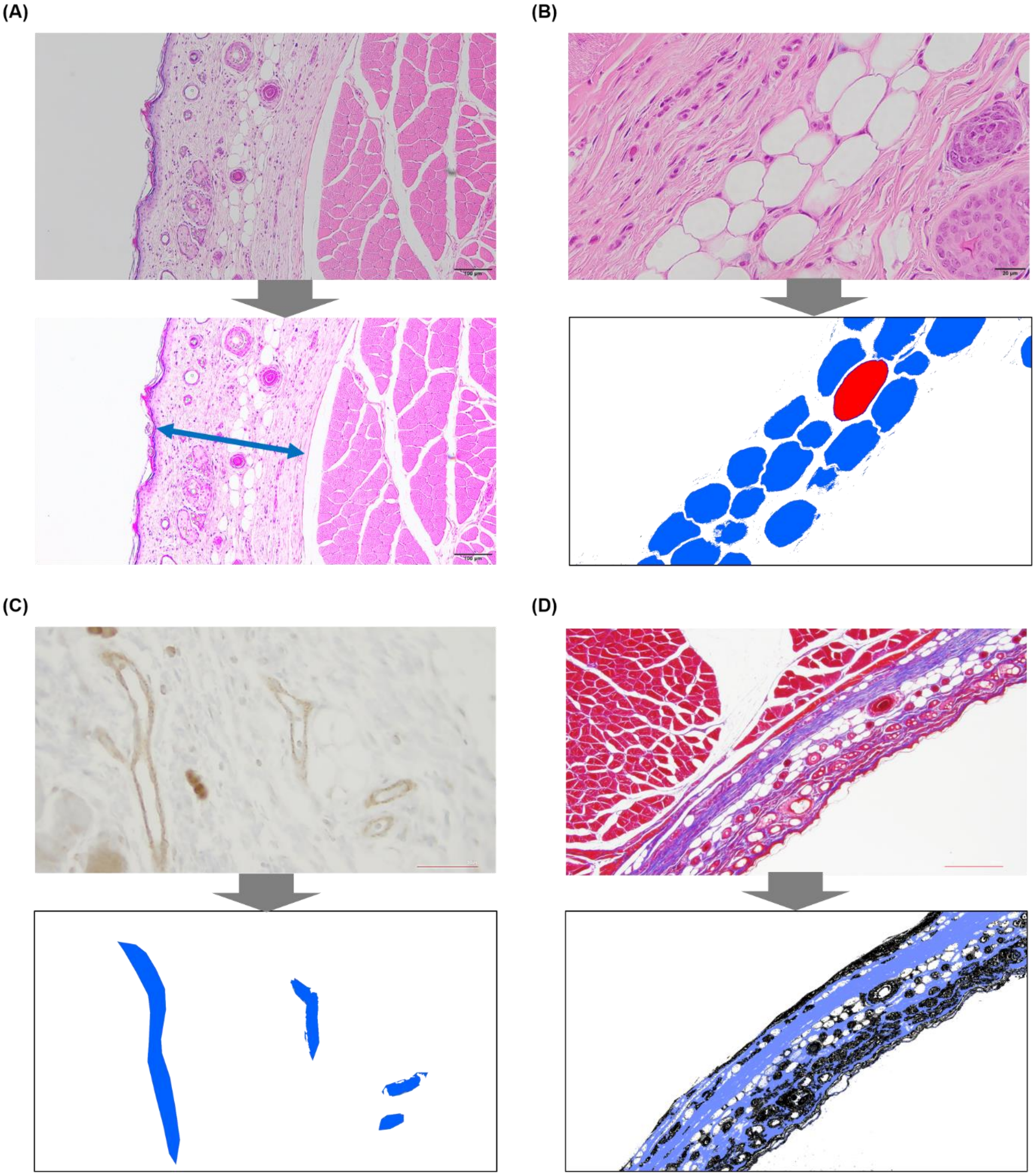


**Supplementary Figure S4.** Representative image-analysis procedures used for quantitative histological assessment. (A) Representative hematoxylin and eosin (H&E)-stained section and measurement of subcutaneous (SC) tissue thickness. (B) Representative H&E-stained SC adipose tissue and segmentation of individual adipocyte profiles. (C) Representative immunohistochemical image of lymphatic vessel (LV) profiles and the corresponding binary masks, and the enclosed cross-sectional areas are shown in blue. (D) Representative Masson’s trichrome (MT)-stained section and color-segmented image used to quantify collagen deposition. Scale bars are shown in the corresponding images.

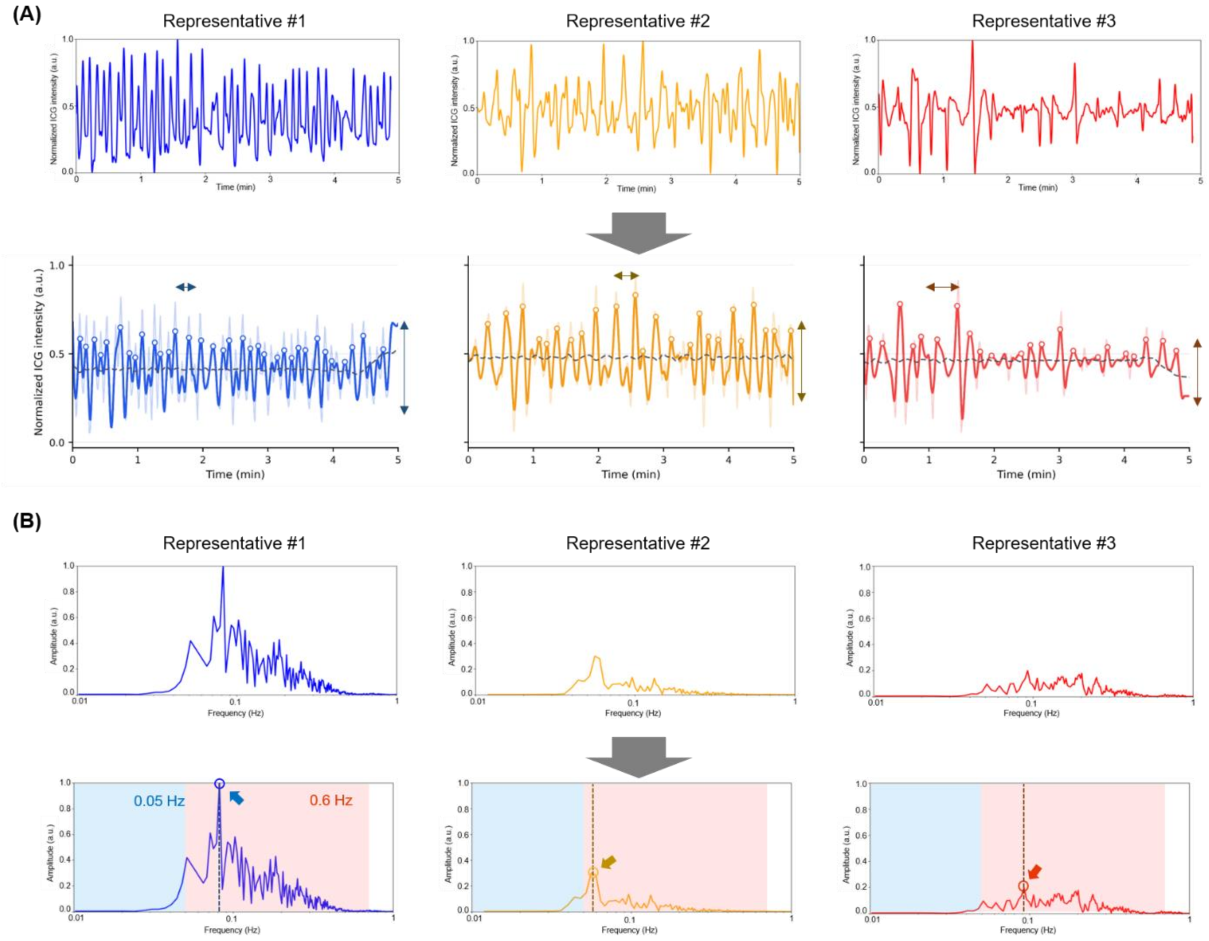



**Supplementary Figure S5.** Extraction of 8 lymphangio-dynamic features from (A) time-domain waveforms and (B) frequency-domain spectra from Fast Fourier transform (FFT). Four time-domain features were derived: oscillation burden (OB), calculated as the time-normalized integral of the absolute baseline-corrected signal; pump strength (PS), representing the characteristic amplitude or prominence of detected peaks; rhythm irregularity (RI), calculated from the coefficient of variation of successive interpeak intervals; and peak rate (PR), defined as the number of detected peaks per minute. Extraction of frequency-domain features from the FFT power spectra. Stasis (ST) and contractile-band activity (CB) were calculated as the relative integrated power within 0.01–0.05 Hz and 0.05–0.60 Hz, respectively, using the total power within 0.01–1.00 Hz as the denominator. Rhythm disorder (RD) was quantified using normalized spectral entropy across the analyzed frequency range, whereas the dominant frequency ($\boldsymbol{f}_{\mathbf{dom}}$) was defined as the frequency exhibiting the maximum spectral power within 0.01–1.00 Hz.

**Supplementary Table S1**. Animal-level raw waveform features

| ID | group | Amplitude component | | Rhythm component | | Frequency component | | Spectral contractile component | |
|---|---|---|---|---|---|---|---|---|---|
| | | OB | PS | RI | RD | PR | $f_{\text{dom}}$ | ST | CB |
| Norm01 | Normal | 1.207 | 4.724 | 0.180 | 0.496 | 5.864 | 0.0978 | 0.008 | 0.937 |
| Norm02 | | 1.841 | 5.000 | 0.240 | 0.528 | 4.980 | 0.0829 | 0.016 | 0.921 |
| Norm03 | | 1.136 | 3.708 | 0.260 | 0.584 | 4.304 | 0.0800 | 0.006 | 0.920 |
| Norm04 | | 0.969 | 3.924 | 0.192 | 0.473 | 4.526 | 0.1037 | 0.008 | 0.938 |
| Norm05 | | 1.390 | 3.830 | 0.221 | 0.500 | 5.215 | 0.0860 | 0.005 | 0.972 |
| Norm06 | | 1.524 | 4.253 | 0.117 | 0.482 | 4.782 | 0.0950 | 0.006 | 0.988 |
| Norm07 | | 1.634 | 4.872 | 0.232 | 0.687 | 5.321 | 0.0980 | 0.009 | 0.961 |
| Norm08 | | 1.192 | 5.171 | 0.173 | 0.51 | 6.814 | 0.1130 | 0.021 | 0.965 |
| Ctrl01 | Control | 0.103 | 1.591 | 0.433 | 0.720 | 2.844 | 0.0470 | 0.277 | 0.633 |

| | | | | | | | | | |
|---|---|---|---|---|---|---|---|---|---|
| Ctrl02 | | 0.090 | 0.700 | 0.582 | 0.798 | 3.539 | 0.0415 | 0.305 | 0.693 |
| Ctrl03 | | 0.321 | 0.568 | 0.624 | 0.691 | 13.154 | 0.1456 | 0.078 | 0.372 |
| Ctrl04 | | 0.102 | 0.279 | 0.574 | 0.650 | 5.389 | 0.0444 | 0.518 | 0.460 |
| Ctrl05 | | 0.176 | 0.247 | 0.459 | 0.895 | 5.387 | 0.1629 | 0.099 | 0.127 |
| Ctrl06 | | 0.032 | 0.072 | 0.721 | 0.732 | 6.464 | 0.0178 | 0.672 | 0.311 |
| Ctrl07 | | 0.411 | 0.081 | 0.815 | 0.91 | 11.812 | 0.1481 | 0.081 | 0.138 |
| Ctrl08 | | 0.115 | 0.628 | 0.671 | 0.781 | 10.211 | 0.0280 | 0.615 | 0.346 |
| HIE01 | HIE | 0.606 | 3.072 | 0.313 | 0.522 | 5.154 | 0.0859 | 0.015 | 0.961 |
| HIE02 | | 0.988 | 2.611 | 0.291 | 0.586 | 4.090 | 0.0681 | 0.003 | 0.962 |
| HIE03 | | 0.819 | 4.191 | 0.172 | 0.553 | 4.265 | 0.0711 | 0.006 | 0.949 |
| HIE04 | | 1.130 | 3.704 | 0.438 | 0.575 | 3.545 | 0.0889 | 0.022 | 0.907 |
| HIE05 | | 1.520 | 2.856 | 0.233 | 0.437 | 5.271 | 0.1274 | 0.004 | 0.930 |
| HIE06 | | 1.125 | 3.043 | 0.223 | 0.483 | 3.827 | 0.0800 | 0.001 | 0.912 |
| LIE01 | LIE | 0.652 | 1.761 | 0.433 | 0.720 | 2.924 | 0.0474 | 0.012 | 0.933 |
| LIE02 | | 0.705 | 1.636 | 0.318 | 0.621 | 3.906 | 0.0652 | 0.044 | 0.834 |
| LIE03 | | 0.318 | 1.607 | 0.416 | 0.612 | 3.792 | 0.0444 | 0.117 | 0.680 |
| LIE04 | | 0.530 | 2.401 | 0.297 | 0.667 | 6.691 | 0.0918 | 0.003 | 0.957 |
| LIE05 | | 0.150 | 2.207 | 0.281 | 0.623 | 2.581 | 0.0741 | 0.025 | 0.767 |
| LIE06 | | 0.025 | 1.802 | 0.324 | 0.521 | 3.025 | 0.0563 | 0.087 | 0.832 |
| LIE07 | | 0.481 | 2.015 | 0.301 | 0.645 | 3.215 | 0.0491 | 0.086 | 0.884 |
| LIE08 | | 0.712 | 1.821 | 0.238 | 0.574 | 6.781 | 0.0715 | 0.006 | 0.961 |

**Supplementary Table S2**. Lymphangio-dynamic features and their physiological interpretation

| Waveform Features | Physiological interpretation | Component |
|---|---|---|
| **Oscillation burden** | Reflects the overall contractile workload or pumping activity of lymphatic vessels | Amplitude |
| **Pump strength** | Reflects lymphatic propulsion strength and drainage-driving contractile force | Amplitude |
| **Rhythm irregularity** | Indicates unstable lymphatic contraction rhythm and dysregulated pumping | Rhythm |
| **Rhythm disorder** | Reflects loss of coordinated lymphatic pumping and rhythm failure | Rhythm |
| **Peak rate** | Represents the effective pumping strength or coordinated propulsion | Frequency |
| **Dominant frequency** | Represents the dominant lymphatic contraction rhythm | Frequency |
| **Stasis** | Reflects lymphatic stasis, ICG pooling, or sluggish drainage | Spectral contractile |
| **Contractile band** | Indicates preservation of organized lymphangion contractile activity | Spectral contractile |

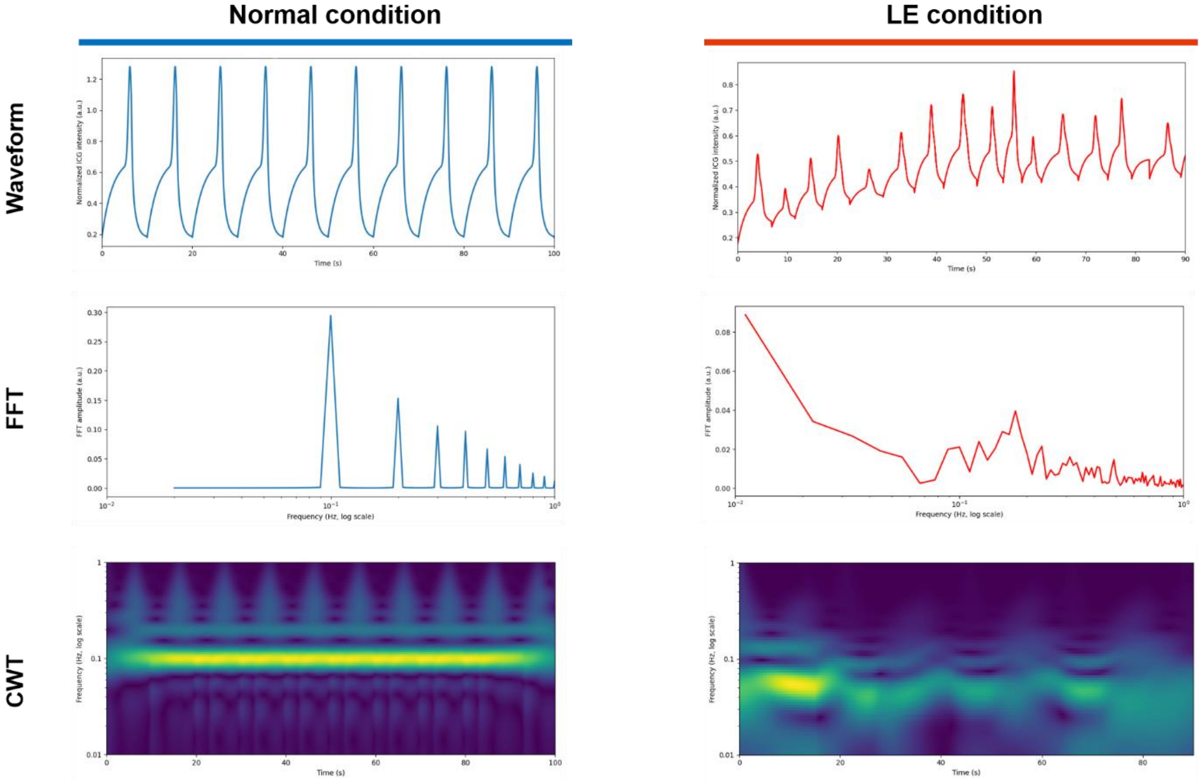


**Supplementary Figure S6.** Mathematical simulation of lymphedema-associated alterations in lymphatic contraction signals. Lymphatic fluorescence-intensity signals were simulated using the mathematical model. These simulated changes qualitatively reproduced the experimentally observed transition from regular lymphatic contraction signals in normal limbs to attenuated, irregular, and spectrally dispersed signals in lymphedematous limbs. The simulation was used to evaluate the internal behavior and physiological consistency of the mathematical signal model rather than as an independent experimental validation.

**Supplementary Table S3.** Cross-validated performance of candidate regression models

| Parameter | Best-performing model | Input feature set | CV ($R^2$) | RMSE | MAE | Pearson ($r$) | Spearman ($\rho$) |
| --- | --- | --- | --- | --- | --- | --- | --- |
| Clearance ratio (a.u.) | Ridge | 8-feature matrix | 0.875 | 11.07 | 9.18 | 0.936 | 0.901 |
| Grip strength (N) | ElasticNet | 3-domain scores | 0.546 | 1.46 | 1.16 | 0.740 | 0.711 |
| SC thickness (μm) | Ridge | 3-domain scores | 0.553 | 73.87 | 57.87 | 0.746 | 0.784 |
| Upper-limb volume ($mm^3$) | ElasticNet | LRI | 0.723 | 81.84 | 69.31 | 0.850 | 0.737 |
| LV area ($μm^2$) | Ridge | LRI | 0.483 | 246.77 | 149.60 | 0.697 | 0.912 |
| MT staining area ratio (a.u.) | Ridge | 3-domain scores | 0.817 | 0.0822 | 0.0704 | 0.905 | 0.892 |

* Values represent held-out predictions obtained using leave-one-animal-out cross-validation (LOAOCV) in the final cohort of 30 animals. The best-performing model for each outcome was selected post hoc according to the highest out-of-fold $R^2$ among the prespecified candidate models. Ridge regularization was fixed at $\alpha=1.0$, and ElasticNet parameters were fixed at $\alpha=0.05$ and L1 ratio=0.5.

**Supplementary Table S4.** Correlations between physiological domains and biological outcomes

| Feature | Clearance ratio (a.u.) | Grip strength (N) | SC thickness (μm) | Upper-limb volume ($mm^3$) | LV area ($μm^2$) | MT staining area ratio (a.u.) |
|---|---|---|---|---|---|---|
| Amplitude component | 0.941 | 0.789 | −0.806 | −0.747 | −0.680 | −0.897 |
| Rhythm component | 0.761 | 0.671 | −0.674 | −0.838 | −0.758 | −0.821 |
| Spectral contractile component | 0.676 | 0.616 | −0.645 | −0.840 | −0.677 | −0.844 |
| Frequency component | 0.015 | 0.041 | −0.043 | 0.180 | 0.179 | −0.010 |
| LRI | 0.856 | 0.747 | −0.765 | −0.870 | −0.760 | −0.920 |

**Supplementary Table S5.** Individual feature–outcome correlations

| Outcome variable | Strongest waveform feature | Spearman (r) | FDR-adjusted (q) | Direction |
|---|---|---|---|---|
| Clearance ratio (a.u.) | *PS* | 0.937 | $1.17 \times 10^{-12}$ | Positive |
| Grip strength (N) | *PS* | 0.785 | $1.45 \times 10^{-6}$ | Positive |
| Dermal thickness (μm) | *PS* | −0.784 | $1.45 \times 10^{-6}$ | Negative |
| Upper-limb volume ($mm^3$) | *CB* | −0.815 | $3.39 \times 10^{-7}$ | Negative |
| LV area ($μm^2$) | *RI* | 0.742 | $9.13 \times 10^{-6}$ | Positive |
| MT staining area ratio (a.u.) | *PS* | −0.878 | $4.31 \times 10^{-9}$ | Negative |

### Supplementary References


1. Taylor R, Jayasinghe UW, Koelmeyer L, Ung O, Boyages J. Reliability and validity of arm volume measurements for assessment of lymphedema. *Phys Ther* [Internet]. 2006;86:205–14. Available from: http://www.ncbi.nlm.nih.gov/pubmed/16445334
2. Cheon H, Gelvosa MN, Kim SA, Song HY, Jeon JY. Lymphatic channel sheet of polydimethylsiloxane for preventing secondary lymphedema in the rat upper limb model. *Bioeng Transl Med*. 2023;8:1–12.
3. Cheon H, Kim SA, Kim B, Jeon JY. Investigation of optimizing indocyanine green solution for in vivo lymphatic research using near-infrared fluorescence indocyanine green lymphangiography. *Sci Rep* [Internet]. 2023;13:14966. Available from: https://doi.org/10.1038/s41598-023-40826-x
4. Cheon H, Woo D-C, Chae YJ, Kim J, Shin T-H, Kim M-H, Kim KW, Jeon JY. Lymphatic-specific magnetic resonance lymphangiography biomarkers for grading lymphedema in animal models. *Sci Rep* [Internet]. 2026;16:10008. Available from: https://www.nature.com/articles/s41598-026-39610-4
5. Ruifrok AC, Johnston DA. Quantification of histochemical staining by color deconvolution. *Anal Quant Cytol Histol* [Internet]. 2001;23:291–9. Available from: http://www.ncbi.nlm.nih.gov/pubmed/11531144
6. Liou J-W, Wang P-S, Wu Y-T, Lee S-K, Chang S-D, Liou M. ECG Approximate Entropy in the Elderly during Cycling Exercise. *Sensors* [Internet]. 2022;22:5255. Available from: https://www.mdpi.com/1424-8220/22/14/5255
7. Cummings SR, Hong N, Cohen AA. Entropy and Human Aging. *Aging Cell* [Internet]. 2025;24. Available from: https://onlinelibrary.wiley.com/doi/10.1111/acel.70292
8. Noor H, Dar NI, Saleem A, Khalid AS, Emaan L. The Influence of Body Posture on Cardiac Autonomic Regulation and Electrocardiogram (ECG) Signal Quality: A Heart Rate Variability and Shannon Entropy Analysis. *Int J Sustain Appl Sci* [Internet]. 2025;3:837–848. Available from: https://dmimultitechpublisher.my.id/index.php/ijsas/article/view/210
9. Jolliffe IT, Cadima J. Principal component analysis: a review and recent developments. *Philos Trans R Soc A Math Phys Eng Sci* [Internet]. 2016;374:20150202. Available from: http://royalsocietypublishing.org/rsta/article/115142
10. Huang S, Hu C, Bell ML, Billheimer D, Guerra S, Roe D, Vasquez MM, Bedrick EJ. Regularized continuous-time Markov Model via elastic net. *Biometrics* [Internet]. 2018;74:1045–1054. Available from: http://www.ncbi.nlm.nih.gov/pubmed/29534304
11. Arashi M, Roozbeh M, Hamzah NA, Gasparini M. Ridge regression and its applications in genetic studies. *PLoS One* [Internet]. 2021;16:e0245376. Available from: https://dx.plos.org/10.1371/journal.pone.0245376
12. Xu QF, Ding XH, Jiang CX, Yu KM, Shi L. An elastic-net penalized expectile regression with applications. *J Appl Stat* [Internet]. 2021;48:2205–2230. Available from: https://www.tandfonline.com/doi/full/10.1080/02664763.2020.1787355
13. Lundberg SM, Lee SI. A unified approach to interpreting model predictions. *Adv Neural Inf Process Syst*. 2017;30.
